# Shared parieto-frontal neural circuitry but distinct neural representations for spatial attention and serial-order retrieval from verbal working memory

**DOI:** 10.64898/2026.12.18.775165

**Authors:** Nina Dolfen, Fran Beirens, Mira Ostyn, Wim Fias, Muhammet Ikbal Sahan

## Abstract

Extensive evidence suggests that serial order information in verbal working memory (WM) is spatially represented, with earlier and later items associated with the left and right sides of space, respectively. Behavioral studies further suggest that retrieving items from WM involves shifts of spatial attention along this internal representation, similar to how spatial attention is directed to locations in the external world. While this evidence suggests that overlapping neural networks are involved, this has never been demonstrated. Here, we used functional magnetic resonance imaging (fMRI) and multivoxel pattern classification to investigate whether attentional orienting in physical space and verbal WM rely on shared neural representations. Specifically, we examined whether neural activity patterns associated with leftward and rightward spatial attention shifts generalize to forward and backward retrieval of serial order information from verbal WM. Our fMRI data showed that these processes recruit overlapping frontoparietal networks. Furthermore, the activation patterns observed across both tasks were consistent with the known organization of the spatial attention network. However, cross-task decoding revealed no evidence of shared neural representations in frontoparietal regions, with significant cross-task decoding observed only in visual regions. These findings suggest that spatial attention and verbal WM retrieval recruit overlapping frontoparietal networks but rely on distinct neural codes, indicating that the spatial organization of mnemonic representations is not isomorphic to that of external space.

## Introduction

Dominant theoretical accounts of working memory (WM) assign a central role to attentional processes (Cowan, 1998; Kiyonaga and Egner, 2013; Oberauer, 2019, 2009). Consistent with this view, evidence from visuospatial WM indicates that orienting attention towards locations in external space and internally represented locations engages overlapping neural circuitry (Gazzaley and Nobre, 2012; Nee and Jonides, 2009; Nobre et al., 2004; Nobre and Gresch, 2025; Zhou et al., 2022). Importantly, the role of spatial attention in WM may not be limited to visuospatial information. Indeed, a growing body of evidence suggests that spatial attention also contributes to selective processing of serially ordered information in verbal WM (Abrahamse et al., 2017, 2014). However, while extensive neuroimaging research has characterized the neural circuitry supporting verbal serial order WM (e.g., Attout et al., 2026, 2022, 2014; Cristoforetti et al., 2022; Majerus et al., 2010, 2006; Maucci et al., 2026), it has never been directly investigated to what extent its underlying attentional operations rely on the same neural mechanisms as attentional orienting in external space.

The ability to temporarily maintain and retrieve information in the correct order, known as serial order processing, is a core function of WM (Baddeley, 2012). It underlies many fundamental cognitive functions such as reasoning, language, and learning (Hitch et al., 2025). A potential link between spatial attention and serial order processing lies in the way serial order information is represented in WM. Accumulating evidence indicates that serial order information is spatially represented, even when the information itself is non-spatial, such as in a sequence of digits or words (Abrahamse et al., 2017, 2014; van Dijck and Fias, 2011). This idea is supported by findings that retrieving items from the beginning of a verbal WM sequence facilitates left hand responses, whereas retrieving items from the end facilitate right hand responses (Ginsburg et al., 2017, 2014; Guida et al., 2016; van Dijck and Fias, 2011), suggesting a left-to-right spatial organization of serial order information in readers of Western languages (Fischer-Baum and Benjamin, 2014).

Such a spatial organization allows spatial attention to operate on serial order representations much as it does on representations in visuospatial WM. Evidence for the involvement of spatial attention in serial order retrieval comes from behavioral studies demonstrating systematic spatial attentional biases (van Dijck et al., 2014, 2013; for reviews see Abrahamse et al., 2017, 2014). Specifically, studies using an adapted version of the Posner dot-detection task have shown that retrieving items from earlier serial positions facilitates the detection of left-sided targets in visual space, whereas retrieving items from later serial positions facilitates the detection of right-sided targets (van Dijck et al., 2014, 2013). Conversely, directing spatial attention toward the left or right side of space facilitates the retrieval of items from earlier or later serial positions of a WM sequence, respectively (De Belder et al., 2015). Given the close link between spatial attention and eye movements (Corbetta, 1998; Rizzolatti et al., 1987; Van Ede and Nobre, 2023), further evidence comes from studies showing that gaze shifts systematically leftward or rightward when retrieving items from earlier and later serial positions in verbal WM, respectively (Rinaldi et al., 2015; Sahan et al., 2022). Importantly, Schroth et al. (2025) demonstrated that both the direction and magnitude of horizontal gaze shifts reflect the relative transitions between successively accessed serial positions in verbal WM (Schroth et al., 2025). Together, these findings suggest that spatial attention not only guides access to individual serial positions but may also support transitions between them.

At the neural level, neuroimaging research indicates that serial order processing in WM recruits regions commonly involved in the control of spatial attention. Spatial attention engages a dorsal frontoparietal network, including intraparietal sulcus (IPS), superior parietal lobule (SPL) and frontal eye fields (FEF; Corbetta, 1998; Nee and Jonides, 2009; Zhou et al., 2022). Interestingly, functional magnetic resonance imaging (fMRI) studies have shown greater activation in several of these regions, most consistently in the right IPS, during the processing of serial order relative to item information in WM (Majerus et al., 2010, 2006; Marshuetz et al., 2000) as well as sensitivity of IPS activity to the ordinal distance between items in verbal WM (Attout et al., 2022, 2014). Multivariate pattern analyses have further revealed that neural activity patterns in regions of the dorsal attention network, including the IPS and FEF, carry information about the serial position of individual items retrieved from verbal WM (Cristoforetti et al., 2022; Maucci et al., 2026). More directly, Attout et al. (2026) examined whether spatial and serial positions share neural representations across tasks (Attout et al., 2026). They found that the neural activity patterns in the left IPS generalized from spatial to corresponding serial positions, particularly during verbal WM encoding. Collectively, these findings demonstrate that frontoparietal regions commonly implicated in the control of spatial attention are involved in the representation and processing of serial order information in verbal WM.

Although these findings point to similarities in the neural mechanisms underlying spatial attentional orienting in external space and internal verbal WM representations, the extent to which they share a common neural basis remains to be investigated. Given the close similarities between attentional selection in perception and visual WM (Griffin and Nobre, 2003; Nobre et al., 2004), one might expect these processes to rely on shared neural activity patterns. Indeed, using closely matched pre-cue and retro-cue tasks, Zhou et al. (2022) demonstrated that neural activity patterns associated with the selection of spatial locations generalized between perceptual attention and visual WM (Zhou et al., 2022). However, overlapping regional recruitment does not necessarily imply shared neural activity patterns. Tamber-Rosenau et al. (2011) showed that attentional shifts between locations in external space and between nonspatial representations in WM recruited overlapping frontoparietal regions but elicited distinguishable multivoxel activity patterns (Tamber-Rosenau et al., 2011). Thus, evidence for shared neural mechanisms underlying external and internal attentional orienting remains mixed.

In the context of serial order WM, an additional challenge is to disentangle the representation of individual serial positions from the direction of attentional shifts involved in accessing them. Shared neural representations of spatial and serial positions do not necessarily imply shared neural mechanisms for shifting between these positions. Previous neuroimaging studies of verbal serial order WM have demonstrated that neural activity patterns carry information about individual serial positions (e.g., Attout et al., 2026; Cristoforetti et al., 2022; Maucci et al., 2026). However, distinguishing earlier from later serial positions does not allow one to disentangle the representation of the accessed position from the directional attentional operations involved in accessing it. This distinction is important because accessing a given item may require a forward or backward shift depending on the previously accessed position. For example, accessing the second item after the first requires a forward shift, while accessing the same item after the third requires a backward shift. Isolating transition direction therefore requires taking into account the relative positions of two successively accessed items. Whether neural activity patterns associated with leftward and rightward shifts in external space generalize to backward and forward transitions between serial positions in verbal WM remains unknown.

Accordingly, the aim of the present study is to investigate the attentional operations involved in shifting through serial order WM. To do so, we combined univariate and multivariate approaches to fMRI data and examined whether attentional shifts in external space and transitions between serial positions in verbal WM recruit shared direction-related activity patterns. Participants first performed a spatial attention localizer task requiring leftward and rightward attentional shifts in visual space, followed by a verbal WM task in which they memorized a sequence of five words and subsequently accessed serial positions in a forward or backward direction. First, univariate conjunction analyses tested for overlapping activation between leftward spatial attention and backward WM transitions, and between rightward spatial attention and forward WM transitions. Next, multivariate cross-classification tested whether neural activity patterns distinguishing leftward from rightward attentional shifts in external space could also discriminate between backward and forward transitions in verbal WM. To this end, a classifier was trained on data from the spatial attention task and tested on data from the verbal WM task. Based on prior evidence that serial order information in verbal WM is represented along an internal left-to-right spatial layout, neural activity patterns associated with leftward and rightward external attentional shifts were expected to generalize to backward and forward transitions within the memorized sequence, respectively.

## Materials and Methods

### Participants

Thirty-three healthy, young adults were recruited to participate in the study. The sample size was informed by previous studies using similar experimental paradigms (Cristoforetti et al., 2026, 2022). All participants were right-handed (Edinburgh Handedness questionnaire; Oldfield, 1971), had normal or corrected-to-normal vision, and reported no history of neurological or psychiatric disorders or medication use. Participants were screened for MRI eligibility prior to participation and were instructed to obtain a good night’s sleep before the experimental session. The study was approved by the UZ Gent ethics committee (Belgian registration number: B6702024000066). All participants gave written informed consent prior to the start of the study and were remunerated for their participation. One participant was excluded from further analyses due to imaging artifacts in the fMRI data. A total of 32 participants (mean age: 23.69 years, range: 18-31, 12 females) were, thus, used in the presented analyses. Participant demographics are summarized in Table 1.

**Table 1.**

| **Participant characteristics** |  |
|---|---|
| Participants (n) | 32 |
| Female (n) | 12 |
| Age (years) | 23.69 ± 3.24 |
| Edinburgh Handedness (laterality quotient) | 0.89 ± .28 |
| Stanford Sleepiness Scale<sup>a</sup> | 2 (IQR: 3) |

***Note.*** Values are presented as mean ± SD unless otherwise indicated. Edinburgh Handedness values represent the laterality quotient, with positive values indicating right-handedness. Stanford Sleepiness Scale scores range from 1 ("Feeling active, vital, alert, or wide awake") to 7 ("No longer fighting sleep; sleep onset soon; having dream-like thoughts"). <sup>a</sup>Median values are reported. IQR: Interquartile Range.

### Procedure

The experiment consisted of one single experimental session. At the beginning of the session, subjective vigilance was assessed using the Stanford Sleepiness Scale (SSS; Maclean et al., 1992). Next, two tasks were completed in the MRI scanner: participants first performed a localizer task for spatial attention, and then a serial order WM task. The spatial attention localizer task served to identify neural activity patterns associated with leftward and rightward attentional shifts in external space. The subsequent serial order WM task served to investigate the direction of attentional shifts between serial positions while controlling for the distance between them. All tasks were implemented in Psychophysics Toolbox (Kleiner et al., 2007) in Matlab R2023b (Mathworks).

### Task and design

#### Attentional localizer task

The attentional localizer task consisted of a modification of the Posner paradigm (Posner, 1980) and served to characterize the neural correlates of leftward and rightward attentional shifts in external space. All stimuli were presented in white against a gray background. The display consisted of three horizontally aligned boxes (unfilled rectangles) positioned to the left, center, and right of the screen. A fixation cross flanked by two arrows was displayed in the central box (Fig. 1A). Participants were instructed to maintain central fixation and respond as quickly as possible whenever a white dot appeared in one of the three boxes (i.e., target locations), using the index finger of their dominant hand. Each trial started with a spatial cue presented in the central box for 300 ms, indicating one of the three possible target locations (left, center, or right). This was conveyed by highlighting the left arrow, central fixation cross, or right arrow in red, corresponding to the left, central, or right box, respectively. The cue was followed by either a short (200–370 ms) or long (1–8 s; truncated exponential distribution, target mean = 2.5 s) cue-to-target interval. Subsequently, a white dot appeared for 150 ms in one of the three boxes. The cue correctly predicted the target location on 80% of trials (valid trials), whereas on the remaining 20%, the target appeared at one of the two uncued locations (invalid trials). Invalid trials occurred exclusively following short cue-to-target intervals. Participants had a response window of 1 s from target onset. Trials were separated by a jittered intertrial interval of 1–10 s (truncated exponential distribution; target mean = 2.5 s). The task comprised six fMRI runs of 60 trials each (360 trials in total), with cue locations and cue validity balanced within each run. Trials with short cue-to-target intervals were used to assess the behavioral effects of cue validity, whereas trials with long cue-to-target intervals were used for neuroimaging analyses (see below). Performance was quantified as hit rate (percentage of correctly detected targets) and mean reaction time (RT; ms) for correct responses.

**Figure 1.**
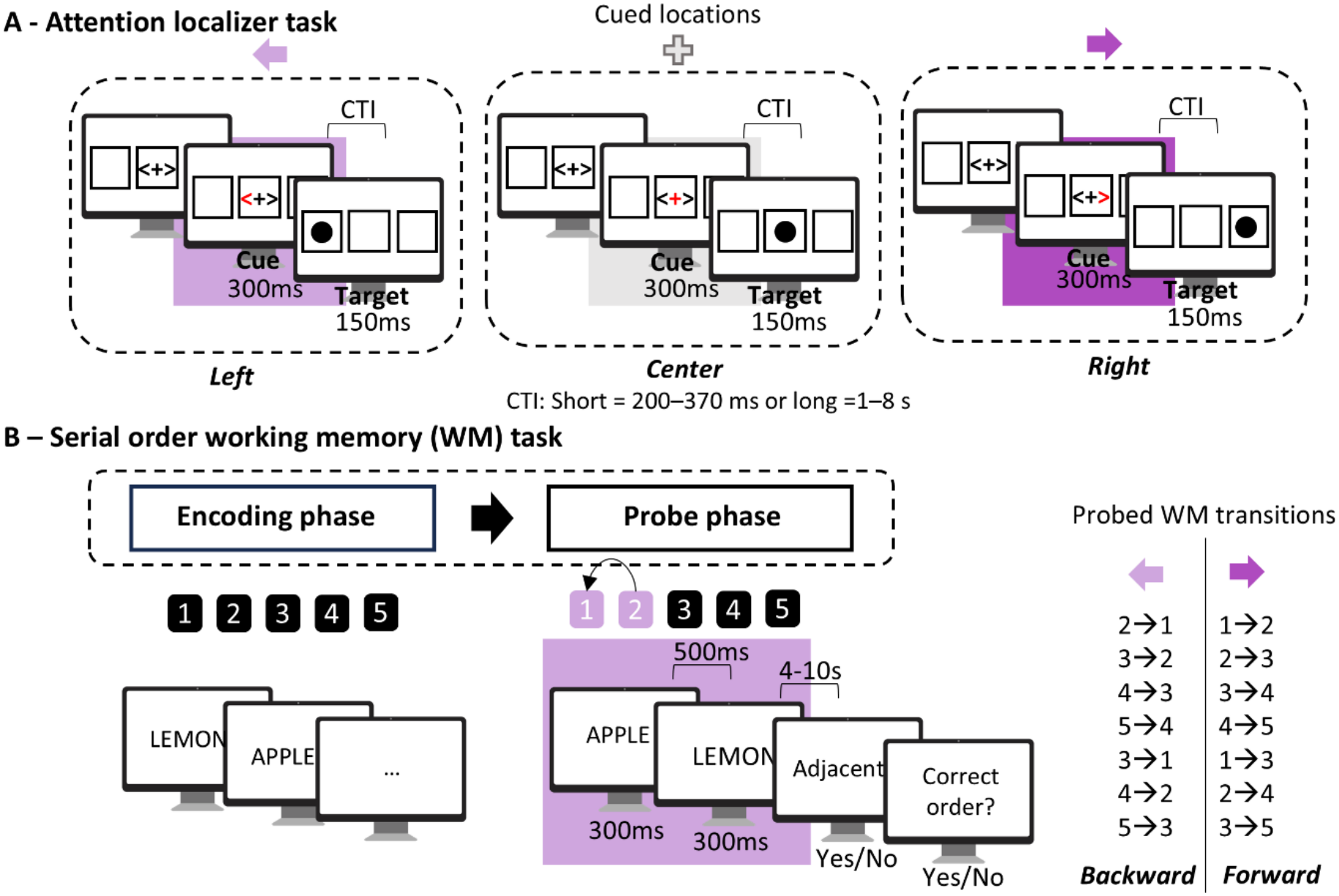
(A) Attentional localizer task. A spatial cue indicated one of three possible target locations (left, center, or right) by highlighting the corresponding symbol in red. Following a short (200–370 ms) or long (1–8 s) cue-to-target interval, a white dot appeared. Participants were instructed to detect the dot within 1 s of target onset. Overall, 80% of trials were valid and 20% were invalid. The task comprised six fMRI runs of 60 trials each (360 trials in total). **(B) Serial order WM task**. Participants encoded a five-word sequence (encoding phase), followed by a probe phase in which two words from the WM sequence were presented sequentially. Participants judged whether the words were adjacent in the memorized sequence and whether they appeared in the correct order. Each sequence was probed using 14 predefined serial-position transitions (seven forward and seven backward). The encoding and probe procedure was repeated for 12 distinct sequences across four fMRI runs.

#### Serial order working memory (WM) task

The WM task consisted of repeated cycles of WM sequence encoding and a subsequent probe phase (Fig. 1B). During encoding, participants memorized a sequence of five words drawn from a pool of 20 Dutch words (10 fruits and 10 vegetables), adopted from Schroth et al. (2025). Each sequence consisted of words from a single semantic category, presented sequentially at the center of the screen in a self-paced manner. Participants were instructed to memorize the words in their order of presentation. Each sequence was presented twice in the same order, with an 8-s rehearsal interval between presentations, followed by a final 10-s rehearsal interval.

Following encoding, participants completed a probe phase consisting of 14 trials. Each trial began with an alerting stimulus (“!”; 1 s), followed by a 1-s fixation cross. Next, two words from the memorized sequence were presented consecutively (each for 300 ms, separated by a 500-ms fixation interval; Fig. 1B). The word pairs were either adjacent (serial distance of 1) or non-adjacent (serial distance of 2) items in the sequence. In both conditions, items were presented in either the correct (forward) or incorrect (backward) serial order relative to the encoded sequence. Each sequence was probed using the same predefined set of 14 transitions, comprising 8 adjacent transitions (4 forward and 4 backward) and 6 non-adjacent transitions (3 forward and 3 backward), presented in pseudorandom order (Fig. 1B). Transitions spanning more than two serial positions were excluded. The rationale for using this task was to investigate the direction of attentional shifts between serial positions in WM while controlling for the distance between them. Following the second word, a jittered fixation interval of 1–8 s (truncated exponential distribution; target mean = 2.5 s) preceded two successive judgments. Participants first indicated whether the two words were adjacent in the memorized sequence (“Were the items adjacent in the sequence?”; Yes/No), and subsequently whether they appeared in the same relative order as during encoding (“Were the items in the correct order?”; Yes/No). Participants were instructed to respond as quickly as possible using the index and middle fingers of their dominant hand. The response mapping (index finger = yes, middle finger = no, or vice versa) was counterbalanced across participants. Each trial ended with a jittered intertrial interval of 4–10 s (truncated exponential distribution; target mean = 4.5 s).

The procedure was repeated for 12 distinct WM sequences, distributed across four fMRI runs, with three sequences per run. Six sequences consisted of fruits and six of vegetables, presented in random order. Within each category, each word appeared in three different sequences and never occupied the same serial position twice. Sequences were pseudorandomly generated for each participant. For each judgment, performance was measured as accuracy (percentage of correct responses) and reaction time (RT, ms) for correct responses.

### Statistical analyses of behavioral data

Behavioral performance was analyzed using repeated-measures analyses of variance (RM ANOVAs). For the attentional localizer task, a 3 (cued location: left, center, right) × 2 (cue validity: valid, invalid) RM ANOVA was performed on reaction time (RT) and hit rate (% detected targets). The primary analysis was restricted to trials with short cue-to-target intervals, as invalid trials occurred only at these intervals. To assess the robustness of the results, the RM ANOVA was repeated including all trials (See supplementary material for corresponding results). For RT, the cue-validity effects (invalid minus valid RT) were computed separately for each cued location. These effects were compared across cue locations using paired-samples t-tests and tested against zero using one-sample *t*-tests.

For the WM task, behavioral performance was analyzed separately for adjacency and serial order judgments. For each judgment, separate 2 (transition direction: forward, backward) × 2 (item-pair distance: adjacent, non-adjacent) RM ANOVAs were performed on RT and accuracy, with both factors treated as within-subject variables. Across all behavioral analyses, *p*-values for follow-up comparisons were Bonferroni-corrected for multiple comparisons within each family of tests. Effect sizes for ANOVA effects are reported as partial eta squared (η²ₚ), and unadjusted 95% confidence intervals (CIs) are reported for *t*-tests.

### MRI data acquisition

Images were acquired with a Siemens 3T Magnetom PrismaFit MRI System (Siemens Medical Systems) and a 64-channel head coil. During the task runs, BOLD signal was acquired with a T2*-weighted gradient-echo EPI sequence in axial orientation covering the whole brain (TR = 1500 ms; TE = 30 ms; FA = 65°; 72 slices; slice thickness = 2.0 mm; no interslice gap; FoV = 208 × 208 mm; matrix size = 104 × 104 × 72; voxel size = 2.0 × 2.0 × 2.0 mm) with slice acceleration Factor 2 (simultaneous multislice acquisition). A structural T1-weighted 3D MP-RAGE sequence (TR = 2225ms, TE = 4.18 ms, TI = 900 ms, FA = 9°, 176 slices, FoV = 256 x 256 mm, matrix size = 256 × 256 × 176, voxel size = 1 × 1 × 1 mm) and fieldmap (gradient-echo fieldmap, TR = 679.0 ms, TE = 4.92 and 7.38 ms, FA = 60°, phase-encoding direction = posterior–anterior) were also obtained during imaging. Head movement was minimized by restraining the participant’s head using a vacuum cushion. Stimuli were displayed on a screen positioned at the back of the scanner, which the subject could comfortably see through a mirror mounted on the standard head coil.

### MRI data preparation and preprocessing

All study data were organized according to the Brain Imaging Data Structure (BIDS; Gorgolewski et al., 2016) specification, using *dcm2bids* (Boré et al., 2023) and preprocessing was performed using fMRIPrep 23.1.3 (Esteban et al., 2018), which is based on Nipype 1.8.6 (Gorgolewski et al., 2011).

#### Preprocessing of B0 inhomogeneity mappings

A *B_0_* nonuniformity map (or *fieldmap*) was estimated from the phase-drift map(s) measure with two consecutive GRE (gradient-recalled echo) acquisitions. The corresponding phase-map(s) were phase-unwrapped with prelude (FSL; Jenkinson, 2003).

#### Preprocessing of anatomical MRI data

The T1-weighted image was corrected for intensity non-uniformity (INU) with N4BiasFieldCorrection (Tustison et al., 2010), distributed with ANTs (Avants et al., 2009, RRID:SCR_004757), and used as T1w-reference throughout the workflow. The T1w-reference was then skull-stripped with a *Nipype* implementation of the antsBrainExtraction.sh workflow (from ANTs), using OASIS30ANTs as target template. Brain tissue segmentation of cerebrospinal fluid (CSF), white-matter (WM) and gray-matter (GM) was performed on the brain-extracted T1w using fast (FSL; RRID:SCR_002823, Zhang et al., 2001). Brain surfaces were reconstructed using recon-all (FreeSurfer 7.3.2, RRID:SCR_001847, Dale et al., 1999), and the brain mask estimated previously was refined with a custom variation of the method to reconcile ANTs-derived and FreeSurfer-derived segmentations of the cortical gray-matter of Mindboggle (RRID:SCR_002438, Klein et al., 2017). Volume-based spatial normalization to standard space (MNI152NLin2009cAsym) was performed through nonlinear registration with antsRegistration (ANTs; Avants et al., 2009), using brain-extracted versions of both T1w reference and the T1w template. The following templates were selected for spatial normalization and accessed with *TemplateFlow* (23.0.0, Ciric et al., 2022): *MNI ICBM 152 Nonlinear Asymmetrical template version 2009c* (Fonov et al., 2011, RRID:SCR_008796; TemplateFlow ID: MNI152NLin2009cAsym).

#### Preprocessing of functional MRI data

For each BOLD run (across all tasks and sessions), the following preprocessing was performed. First, a reference volume and its skull-stripped version were generated using a custom methodology of *fMRIPrep*. Head-motion parameters with respect to the BOLD reference (transformation matrices, and six corresponding rotation and translation parameters) are estimated before any spatiotemporal filtering using mcflirt (FSL, Jenkinson et al., 2002). The estimated *fieldmap* was then aligned with rigid-registration to the target echo-planar imaging (EPI) reference run. The field coefficients were mapped on to the reference EPI. The BOLD reference was then co-registered to the T1w reference using bbregister (FreeSurfer) which implements boundary-based registration (Greve and Fischl, 2009). Co-registration was configured with six degrees of freedom. Several confounding time-series were calculated for each functional run based on the *preprocessed BOLD*: framewise displacement (FD), DVARS and three region-wise global signals. The three global signals are extracted within the CSF, the WM, and the whole-brain masks. Three probabilistic masks (CSF, WM and combined CSF+WM) were generated in anatomical space. Finally, these masks are resampled into BOLD space and binarized by thresholding at 0.99 (as in the original implementation, Behzadi et al., 2007). Additional preprocessing differed between the univariate and multivariate analyses. For univariate analyses, preprocessed fMRI data in MNI space (MNI152NLin2009cAsym) were spatially smoothed using a Gaussian kernel with a full width at half maximum (FWHM) of 8 mm. For multivariate pattern analyses, spatial smoothing was performed in native space as part of the classification pipeline, using a Gaussian kernel with a FWHM of 4 mm. For each functional run, the fMRI time series were additionally detrended to remove low-frequency signal drifts and nuisance-related variance using fMRIPrep-derived confound regressors, including six head-motion parameters and their temporal derivatives, framewise displacement, global signal, and six anatomical CompCor components.

### fMRI data analysis

We first used univariate conjunction analyses to identify regions that were commonly activated by spatial attention shifts in the localizer task and by transitions through the memorized sequence in the WM task. These regions served as ROIs for the multivariate pattern analyses, which were performed on preprocessed fMRI data in native space. In the multivariate analyses, we first tested whether the direction of shifts could be decoded within each task (within-task decoding), and then whether classifiers trained to discriminate leftward from rightward attention shifts in the localizer task generalized to backward and forward transitions in the WM task (cross-task decoding).

#### Univariate conjunction analysis

Univariate analyses were performed using Statistical Parametric Mapping (SPM12; Wellcome Department of Imaging Neuroscience, London, UK) and served to define the ROIs for the multivariate pattern analyses. Specifically, we aimed to identify regions that were commonly activated by leftward or rightward attention shifts in external space (localizer task) and by backward or forward transitions in internal WM space (WM task), respectively. Analyses followed a two-level approach, with fixed effects at the first level and random effects at the second level. At the first level, two general linear models (GLMs) were estimated for each participant, one per task.

For the attentional localizer task, the GLM included separate regressors for each cue location (left, center, right) and each target location (left, center, right), with events modeled as delta (stick) functions time-locked to their onset (duration 0 ms). Cues and targets of trials with a short cue-to-target interval, and of long trials with an erroneous response (i.e., a premature response or no response to the target), were modeled in a separate regressor of no interest. For the WM task, forward and backward probe phases were modeled irrespective of the ordinal distance between probes with separate regressors, each as a boxcar function time-locked to the onset of the first probe and spanning the duration of the probe phase. Additional regressors modeled the encoding and judgment phases as boxcar functions with their corresponding durations. Probe and judgment phases of trials with an incorrect order judgment were modeled as events of no interest. In both GLMs, head motion parameters were included as regressors of no interest. All regressors were convolved with the canonical hemodynamic response function. Low-frequency drifts were removed with a high-pass filter (cut-off period 128 s), and serial correlations were accounted for with an autoregressive model (order 1) plus white noise, estimated with restricted maximum likelihood (ReML). For each participant, the following contrasts were computed. For the localizer task, cue-related activation during leftward and rightward attention shifts was contrasted with the center (no-shift) condition (i.e., [left] > [center] and [right] > [center]). For the WM task, we computed the main effects of forward and backward transitions during the probe phase against the implicit baseline (i.e., [forward] and [backward]), as this task did not include a neutral condition without a shift.

At the group level, the first-level contrast images were entered into one-sample *t*-tests, and conjunction analyses were used to identify regions that were commonly activated by (1) leftward attention shifts and backward transitions (Left > Center ∩ Backward) and (2) rightward attention shifts and forward transitions (Right > Center ∩ Forward). To assess the statistical significance of overlapping regional recruitment, statistical inferences were performed at a threshold of *p<*0.05 after family-wise error (FWE) correction for multiple comparisons over small spherical volumes (small volume correction (SVC) approach; Poldrack, 2007). Spheres (10-mm radius) were centered on coordinates from literature in regions of interest (see Supplementary Material). An additional correction for multiple volumes of interest was performed using the false discovery rate (FDR) correction (Benjamini and Hochberg, 1995) within each contrast (*P<*0.05). ROIs for the multivariate analyses were defined independently of the SVC. All clusters exceeding p < .001 (uncorrected) with at least 20 voxels were used as candidate ROIs (Supplementary Table 1), irrespective of whether they survived SVC. Clusters spanning both hemispheres were split along the midsagittal plane (MNI *x* = 0) into separate left and right ROIs, excluding voxels on the midline. ROIs were defined in MNI space, extracted and binarized in SPM, and transformed into each participant’s native T1w space using Advanced Normalization Tools (ANTs; Avants et al., 2009). To exclude non-brain and non-gray-matter voxels, each ROI mask was intersected with the participant-specific brain mask and gray matter mask obtained from fMRIPrep (Esteban et al., 2018), retaining voxels inside the brain mask with a gray matter probability above zero. The masks were subsequently resampled to the resolution of the functional images (2 mm isotropic, native space) using nearest-neighbour interpolation. In total, this resulted in 19 ROIs: 7 from the Left > Center ∩ Backward conjunction and 12 from the Right > Center ∩ Forward conjunction. ROI sizes are reported in Supplementary Table 2.

#### Multivariate pattern analyses

Multivariate pattern analyses were performed in two steps. First, we assessed within-task decoding, separately for the attentional localizer task and for the WM task, using leave-one-run-out cross-validation. Second, we assessed cross-task decoding, in which classifiers trained on the localizer task were tested on the WM task. Analyses were conducted separately for each participant using the open-source Python packages Nilearn (version 0.12.0; Abraham et al., 2014) and scikit-learn (version 1.6.1; Pedregosa et al., 2011). Both steps used the same ROIs and classifier approach. For each ROI, time series were extracted for all voxels and z-scored over time within each functional run. To account for the hemodynamic delay, the average activity pattern across TRs 3–4 (4.5–6 s) after event onset was used as the pattern for each trial (for a similar approach, see e.g., Wittkuhn and Schuck, 2021). Classification was performed using linear support vector machine (SVM) classifiers (C = 1). To address potential class imbalances, the Synthetic Minority Oversampling Technique (SMOTE) was applied to the training data only.

##### Within-task decoding

In the attentional localizer task, classifiers were trained to discriminate leftward from rightward attention shifts. We focused on brain activity following cue presentation, when participants were expected to shift their attention (Fig. 1), and included correctly performed trials with long cue-to-target intervals. In the WM task, classifiers were trained to discriminate forward from backward transitions. We focused on brain activity following the presentation of the second WM probe, when participants were cued to transition their attention through the WM sequence (Fig. 1). Only trials with a correct serial order judgment were included, and blocks with an order-judgment accuracy of 60% or lower were excluded. For each task, classifier performance was evaluated using leave-one-run-out cross-validation. On each iteration, the classifier was trained on all but one run and tested on the remaining run, until each run had served as the test set once. For each ROI and participant, performance was quantified as balanced accuracy, that is the mean of the classification accuracies for the two classes (leftward and rightward shifts, or forward and backward transitions). Whereas the localizer analysis identified whether the ROIs carried information about the direction of spatial attention shifts, the WM analysis tested whether the same ROIs contained information about transition direction.

##### Cross-task decoding

Cross-task decoding was assessed only in the ROIs that showed significant within-task decoding in the attentional localizer task (i.e., significant after FDR correction, Benjamini and Hochberg, 1995; see below). For each selected ROI and participant, a final classifier was trained on all localizer runs and applied to the individual WM trials, using the same trial selection and time window as in the within-task decoding of the WM task. Forward transitions in WM were equated with rightward attention shifts, and backward transitions with leftward attention shifts. Classifier predictions were compared with these expected directions, and decoding accuracy was computed separately for forward and backward transitions and combined into a balanced accuracy. In addition, because the decision boundary learned in the localizer task need not be optimal for the WM task, we computed for each participant and ROI the area under the curve (AUC) from the classifier’s continuous decision values (see Rissman et al., 2010, for a similar use of AUC in cross-task fMRI decoding). The AUC reflects how well forward and backward trials are separated by these decision values, independent of the exact position of the decision boundary, with 0.5 indicating chance level (Fawcett, 2006). Such criterion-free measures have been recommended over accuracy for assessing classifier generalization (King and Dehaene, 2014).

##### Control analyses

Restricting the multivariate analyses to these conjunction-defined regions allowed us to test whether regions recruited by both tasks also share the same underlying activity patterns, as overlapping activation does not by itself imply shared representations. We defined separate conjunctions for the two directions, rather than a single conjunction across all conditions, to remain sensitive to direction-specific recruitment, i.e., regions engaged by shifts in one direction only, which a combined conjunction would miss. However, because each conjunction was defined for one direction, ROI selection was not fully independent of the direction of attention. We therefore repeated all multivariate analyses in ROIs defined independently of the direction of attention, using the (Left + Right) > Center contrast of the localizer task (p < .001, uncorrected; Supplementary Table 3). The resulting 10 ROIs are listed in Supplementary Table 4.

##### Statistical analysis

For each ROI, mean decoding accuracies (within-task and cross-task) were compared against the theoretical chance level of 50%, and mean AUCs against .5, using one-sided one-sample *t*-tests, testing the a priori hypothesis that performance would exceed chance. Decoding accuracies for the two classes (leftward vs. rightward shifts; forward vs. backward transitions) were compared using two-sided paired-samples *t*-tests. All *p*-values were corrected for multiple comparisons using the FDR (Benjamini and Hochberg, 1995). For within-task decoding, correction was applied across the 19 ROIs, separately for each task. For cross-task decoding, correction was applied across the ROIs included in the transfer analysis (i.e., the ROIs showing significant decoding in the localizer task). Comparisons between leftward and rightward shifts (localizer task) and between forward and backward transitions (WM task and cross-task decoding) were corrected in the same way.

## Results

### Behavioral results

#### Attentional localizer task

Overall target detection performance on the localizer task was high (hit rate across all trials: M = 95.31%, SD = 4.40%; see Supplementary Results for detailed hit rate analyses). For trials with short cue-to-target intervals, responses were faster on validly than on invalidly cued trials (main effect of cue validity: *F*_(1, 31)_ = 77.36, *p* < .001, η²ₚ = .714) and this effect depended on the cued location (interaction between cued location and cue validity: *F*_(2, 62)_ = 70.48, *p* < .001, η²ₚ = .695; Fig. 2A). RT did not differ between cued locations overall (main effect of cued location: *F*_(2, 62)_ = 0.41, *p* = .67, η²ₚ = .013). Follow-up analyses of the cue-validity effects (invalid − valid RT) revealed significantly positive effects for left (*t*_(31)_ = 10.59, *p_Bonferroni_* < .001, 95% CI [46.75, 69.06] ms; Fig. 2B) and right cues (*t*_(31)_ = 10.10, *p_Bonferroni_* < .001, 95% CI [51.46, 77.50] ms; Fig. 2B), indicating faster responses on valid than on invalid trials. No such effect was observed for center cues (*t*_(31)_ = −1.52, *p_Bonferroni_* = .415, 95% CI [−19.98, 2.91] ms; Fig. 2B). Cue-validity effects for left and right cues were significantly larger than for center cues (both *p_Bonferroni_* < .001; Fig. 2B) and did not differ from each other (*t_(_*_31)_ = −1.16, *p_Bonferroni_* = .760, 95% CI [−18.09, 4.94] ms). In summary, these results indicate that left and right cues effectively shifted attention toward the cued locations. The same pattern of results was observed when all trials (i.e., with short and long cue-to-target intervals) were included in the RT analyses (see Supplementary Results).

**Figure 2.**
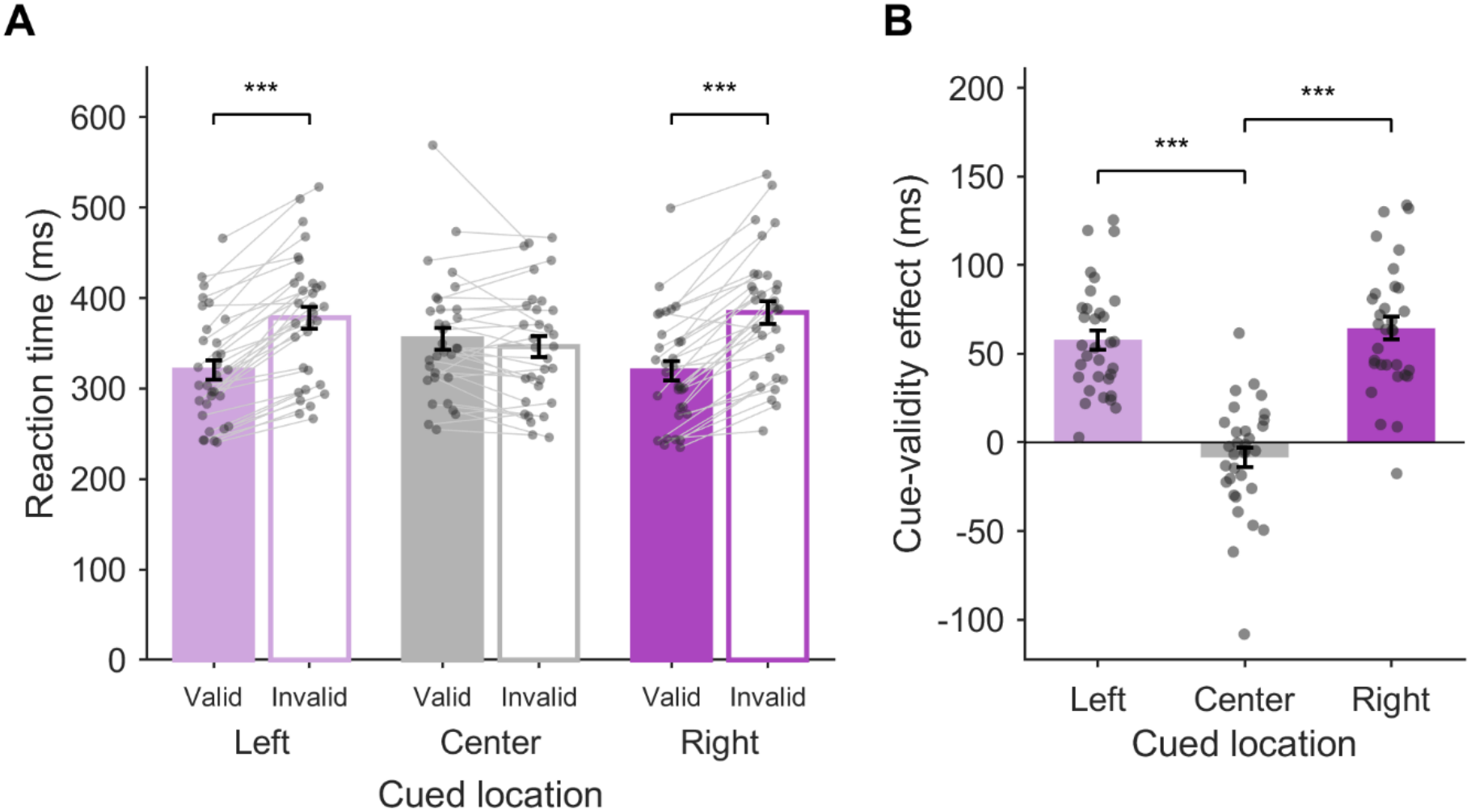
Cueing effects on reaction time as a function of cued location in the attention localizer task. **(A)** Mean reaction time (RT, in ms) on valid and invalid trials for left, center, and right cues during short cue-to-target intervals. Planned pairwise comparisons showed that responses were significantly faster on valid than on invalid trials for left cues (*t_(_*_31)_ = 10.59, *p*_Bonferroni_ < .001) and right cues (*t*_(31)_ = 10.10, *p*_Bonferroni_ < .001), but did not differ significantly for center cues (*t*_(31)_ = -1.52, *p*_Bonferroni_ > .1). **(B)** Mean cue-validity effects (invalid minus valid reaction time [RT], in ms) for left, center, and right cues during short cue-to-target intervals. Positive values indicate faster responses on valid compared with invalid trials. Cue-validity effects were significantly larger for left and right cues than for center cues (both *p* < .001), whereas left and right cues did not differ significantly (*p* = .760). Bars represent group means with individual data overlaid (*N* = 32), error bars indicate ±1 standard error of the mean (SEM). Brackets indicate significant pairwise comparisons after correction for multiple comparisons (*** *p* < .001).

#### Serial order WM task

In the serial order WM task, participants performed with high overall accuracy (*M* = 94.36%, *SD* = 4.72%; adjacency: *M* = 95.13%, *SD* = 4.14%; serial order: *M* = 93.59%, SD = 6.21%). Accuracy was higher for forward than backward transitions in adjacency judgments (*F*_(1, 31)_ = 29.95, *p* < .001, η²*ₚ* = .491; Fig. 3A) and for adjacent than non-adjacent pairs in serial order judgments (*F*(1, 31) = 5.49, *p* = .026, η²*ₚ* = .150; Fig. 3B). No other significant effects on accuracy were observed (all *F*s ≤ 2.85, all *p*s ≥ .101, all η*ₚ*² ≤ .084). Reaction times were slower for backward than forward transitions in both adjacency judgments (main effect of transition direction: *F*_(1, 31)_ = 90.80, *p* < .001, η²ₚ = .745; Fig. 3C) and serial order judgments (main effect of transition direction: *F*_(1, 31)_ = 19.18, *p* < .001, η²ₚ = .382; Fig. 3D). Responses were also slower for non-adjacent than adjacent item pairs in both judgments (main effect of item-pair distance: adjacency, *F*_(1, 31)_ = 42.73, *p* < .001, η²ₚ = .580; serial order, *F*_(1, 31)_ = 12.68, *p* = .001, η²ₚ = .290). For adjacency judgments, transition direction and item-pair distance interacted (*F*_(1, 31)_ = 5.55, *p* = .025, η²ₚ = .152), with a larger RT increase for non-adjacent relative to adjacent pairs during forward than during backward transitions (see Supplementary Fig. S1 for follow-up comparisons). For serial order, the interaction between transition direction and item-pair distance was not significant (*F*_(1, 31)_ = 2.69, *p* = .111, η²ₚ = .080). Together, these results indicate that participants performed both judgments with high accuracy, and that retrieval was slower for backward than forward transitions in both judgments.

**Figure 3.**
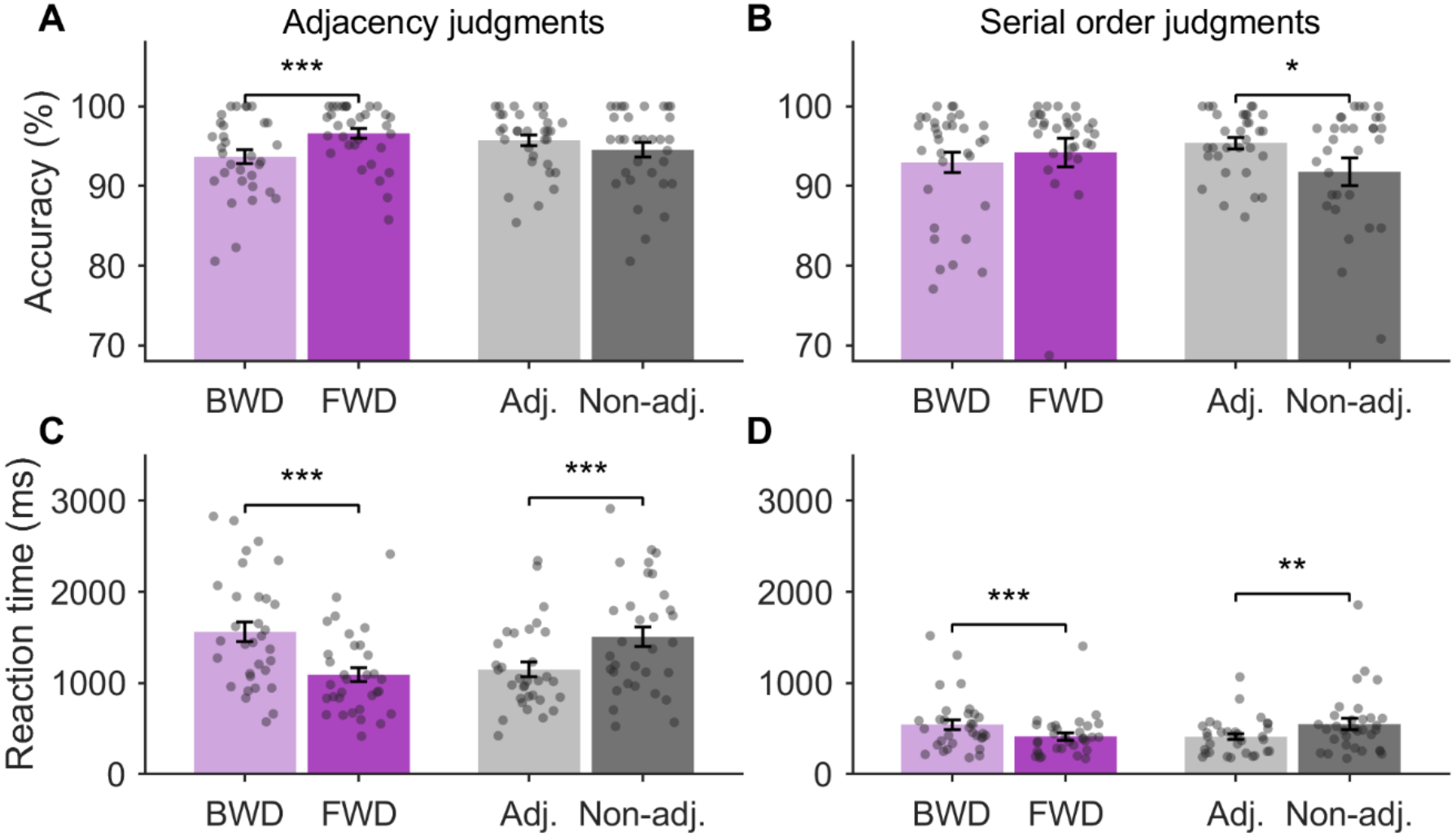
Behavioral performance during the serial order WM task. Mean accuracy (% correct; A, B) and reaction time (ms; C, D) for adjacency (A, C) and serial order (B, D) judgments. Results are shown separately for the main effects of transition direction (BWD, backward; FWD, forward; averaged across item-pair distance, purple) and item-pair distance (Adj., adjacent; Non-adj., non-adjacent; averaged across transition direction, gray). Brackets indicate significant main effects from the 2 × 2 RM ANOVAs (*p < .05, **p < .01, ***p < .001). The full 2 × 2 pattern, including the significant interaction for adjacency RT, is shown in Supplementary Fig. S1. Bars represent group means with individual data overlaid (N = 32); error bars indicate ±1 standard error of the mean (SEM).

### Univariate conjunction analyses

To identify regions engaged both by attention shifts in external space and by transitions through the WM sequence, we performed two conjunction analyses. Based on the hypothesized left-to-right spatial organization of serial order in WM, in which earlier items are represented to the left of later items, we tested for shared activation between leftward attention shifts and backward transitions (Left > Center ∩ Backward), and between rightward attention shifts and forward transitions (Right > Center ∩ Forward). In brief, both conjunctions revealed overlapping recruitment of dorsal frontoparietal regions during shifts of attention in external space and transitions through internally maintained serial order information (Table 2). Specifically, the Left > Center ∩ Backward conjunction revealed overlapping activation in the right superior parietal lobe and intraparietal sulcus (IPS), whereas the Right > Center ∩ Forward conjunction revealed overlapping activation predominantly in the left superior parietal lobe and IPS, with a smaller cluster in the right superior parietal lobe. Both conjunctions additionally revealed overlapping activation in bilateral occipital and precentral regions with the latter encompassing dorsal premotor cortices and frontal eye-fields (FEF). The Right > Center ∩ Forward conjunction further revealed clusters in the right cerebellum and the left middle temporal gyrus.

**Table 2.** . Univariate conjunction analysis of spatial attention shifts and WM probing.

| **Contrast** | **Peak** | **X mm** | **Y mm** | **Z mm** | **T** | ***P<sub>FWE</sub>*** |
|---|---|---|---|---|---|---|
| Left>Center ∩ Backward |  |  |  |  |  |  |
|  | R Occipital fusiform gyrus | 22 | -88 | -4 | 6.67 | <.001 |
|  | R SPL/IPS | 18 | -66 | 60 | 5.50 | <.001 |
|  | R Precentral gyrus (PMd/FEF) | 38 | -2 | 56 | 5.26 | <.001 |
|  | R IPS | 32 | -76 | 28 | 4.81 | .001 |
|  | L Lingual gyrus | -14 | -88 | -8 | 4.35 | .004 |
|  | L Precentral gyrus (PMd) | -18 | -18 | 70 | 4.30 | † |
| Right > Center ∩ Forward |  |  |  |  |  |  |
|  | L Occipital pole | -16 | -90 | -6 | 6.64 | <.001 |
|  | L IPS | -24 | -80 | 26 | 5.31 | <.001 |
|  | L Precentral gyrus (PMd/FEF) | -30 | -8 | 50 | 4.94 | .001 |
|  | L SPL/IPS | -18 | -62 | 54 | 4.55 | .002 |
|  | R Cerebellum VI (lateral) | 32 | -56 | -32 | 4.62 | .002 |
|  | R Cerebellum VI (medial) | 14 | -72 | -20 | 4.41 | .003 |
|  | R Occipital fusiform gyrus | 20 | -84 | -4 | 4.38 | .004 |
|  | R Precentral gyrus (PMd/FEF) | 30 | -8 | 50 | 4.12 | .006 |
|  | R SPL | 14 | -64 | 58 | 3.98 | .009 |
|  | R Cerebellum Crus II | 8 | -76 | -38 | 3.72 | .015 |
|  | L Middle temporal gyrus | -50 | -54 | 8 | 3.68 | .016 |

Notes: Significance level set at *p*<sub>corr</sub> <0.05 corrected for multiple comparisons (FWE) over small volumes. All reported results survived the additional FDR correction for multiple comparisons. † No suitable literature coordinate was available for small volume correction; this peak is reported at p < .001, uncorrected. Coordinates are in MNI space. Anatomical labels were obtained from the SPM Anatomy Toolbox (Eickhoff et al., 2005). SPL = superior parietal lobe; IPS = intraparietal sulcus; PMd = dorsal premotor cortex; FEF = Frontal eye fields; L = left; R = right.

### Multivariate analyses

The univariate conjunction analyses showed that shifts of attention in external space and transitions through the memorized sequence engage overlapping regions (Table 2). However, overlapping activation does not imply that both processes rely on the same neural representations: a region may be recruited by both tasks while expressing distinct activity patterns in each. We defined 19 ROIs from the clusters of the same conjunction analyses at p < .001, uncorrected (Fig. 4; Supplementary Table 1). Table 2 reports the peaks within these conjunctions that were significant after SVC. Next, we tested whether these ROIs carried information about the direction of shifts within the different tasks, and finally whether classifiers trained on leftward and rightward attention shifts in the localizer task generalized to backward and forward transitions in the WM task.

**Figure 4.**
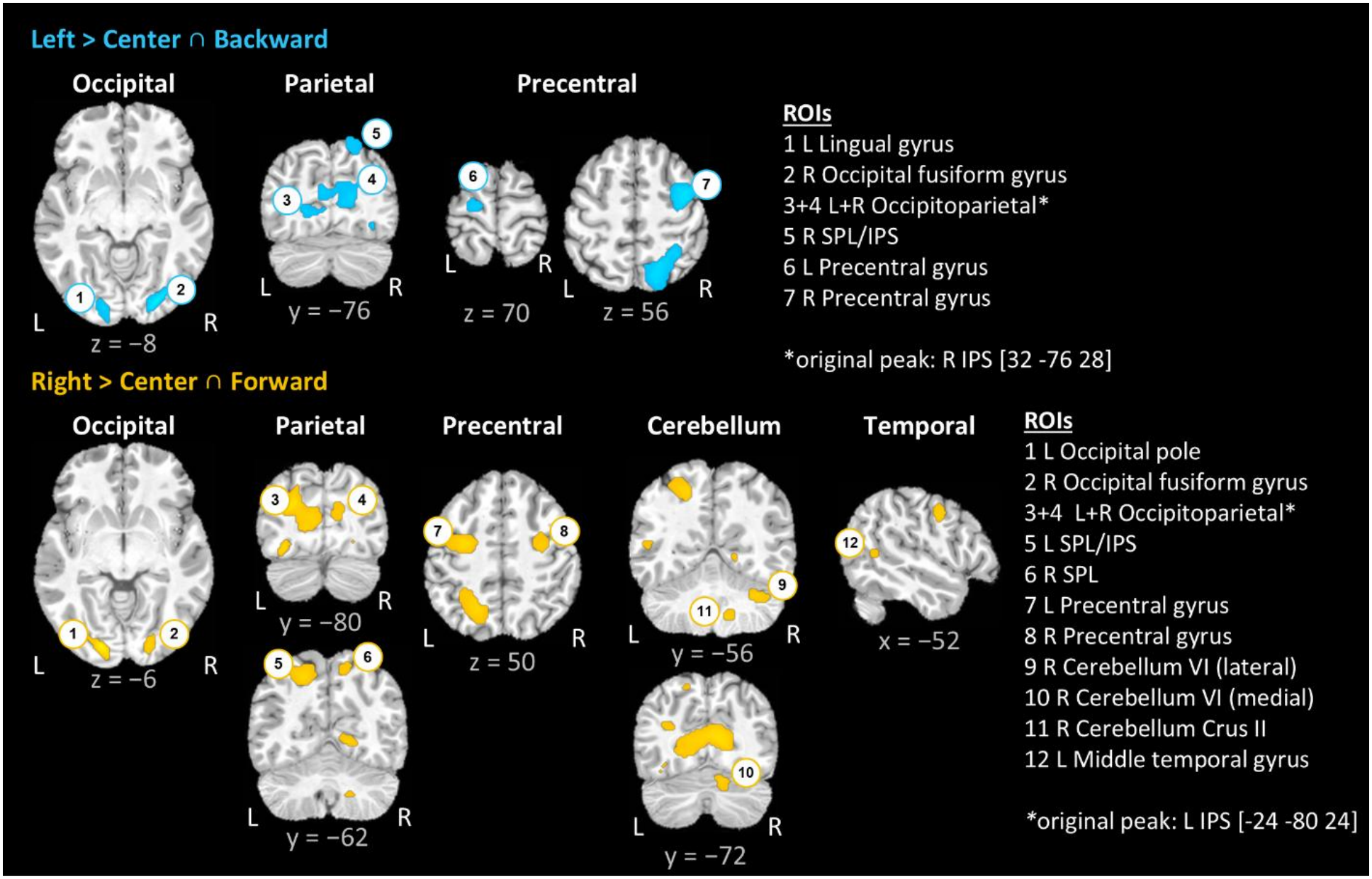
Regions of interest (ROIs) defined by the univariate conjunction analyses. Top: Left > Center ∩ Backward (blue; 7 ROIs). Bottom: Right > Center ∩ Forward (yellow; 12 ROIs). Clusters are shown on axial (*z*), coronal (*y*) and sagittal (*x*) slices in MNI space, grouped by region (occipital, parietal, precentral, cerebellar, temporal), and were thresholded at *p* < .001 (uncorrected) with a minimum cluster size of 20 voxels. Numbers identify the ROIs within each conjunction (see legend) and correspond to the numbering used in Figures 5 and 6. *The occipitoparietal clusters (3 + 4) spanned both hemispheres and were split along the midsagittal plane into a left and a right ROI; the original peak of the bilateral cluster is given in the legend. Slices are displayed in neurological convention (L = left, R = right). Peak coordinates are reported in Supplementary Table 1; the number of voxels per ROI across participants is reported in Supplementary Table 2.

#### Within-task decoding

In the attentional localizer task, leftward and rightward attention shifts could be decoded above chance in 11 of the 19 ROIs (Fig. 5A; Table 3). Decoding was significantly above chance in all occipital and parietal ROIs except the L occipitoparietal ROI of the Left > Center ∩ Backward conjunction (*p*_FDR_ = .312). It was also significant in the R precentral ROI of the Left > Center ∩ Backward conjunction. Decoding did not reach significance in the remaining ROIs (all *p*_FDR_ ≥ .17) and decoding accuracies did not differ between leftward and rightward shifts in any ROI (all *p*_FDR_ ≥ .63). Within the WM task, forward and backward transitions could be decoded above chance in 12 of the 19 ROIs after FDR correction (Fig. 5B; Table 3). Significant decoding was observed in all occipitoparietal and superior parietal ROIs, in three of the four precentral ROIs (not in the L precentral ROI of the Left > Center ∩ Backward conjunction; *p*_FDR_ = .089), in the lateral R cerebellum VI ROI and in the L middle temporal gyrus. Decoding accuracies in these regions did not differ between forward and backward trials in any ROI (all *p*_FDR_ ≥ .83). Decoding did not reach significant in the other ROIs.

**Figure 5.**
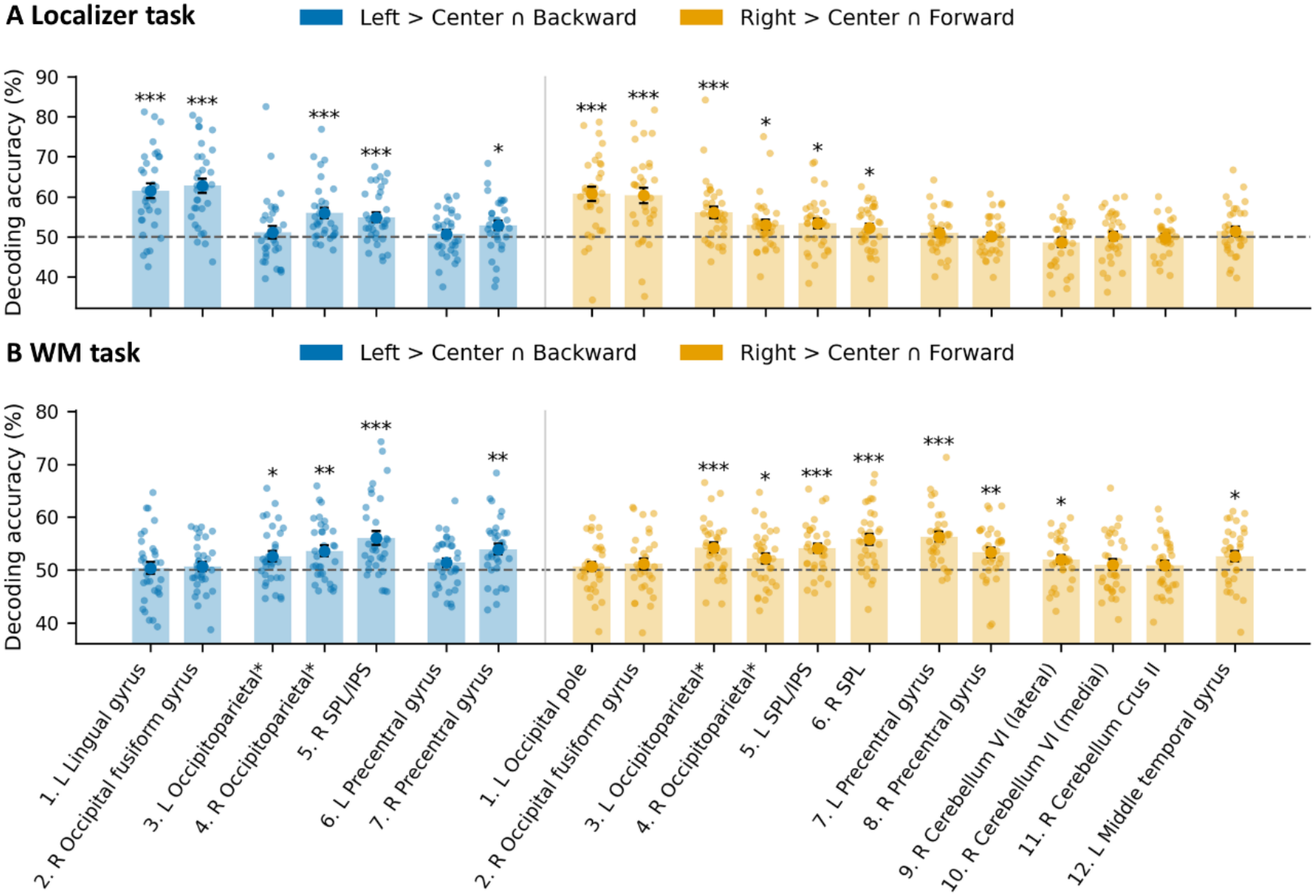
Decoding accuracy in the 19 ROIs defined by the univariate conjunction analyses. Blue and orange indicate ROIs defined by the Left > Center ∩ Backward and Right > Center ∩ Forward conjunctions, respectively. (A) Cross-validated decoding of leftward vs. rightward attention shifts within the attentional localizer task. (B) Cross-validated decoding of forward vs. backward transitions within the serial order WM task. Individual dots represent participant-level decoding accuracies. Group means are shown with error bars representing ±1 SEM. The dashed horizontal line indicates chance-level performance (50%). Asterisks indicate significant above-chance decoding (one-sided one-sample *t*-tests, FDR-corrected across ROIs; *p < .05, **p < .01, ***p < .001). Numbers correspond to the ROI numbering in Figure 4; ROI names marked with an asterisk were part of a cluster spanning both hemispheres that was split along the midsagittal plane into a left and a right ROI.

**Table 3.** Leave-one-run-out cross-validation decoding accuracy (%) per ROI for the attentional localizer task and the serial order WM task.

|  | **Localizer task** |  |  | **WM task** |  |  |
| **Region** | ***M* (*SD*)** | ***t*(31)** | ***p*<sub>FDR</sub>** | ***M* (*SD*)** | ***t*(31)** | ***p*<sub>FDR</sub>** |
|---|---|---|---|---|---|---|
| **Left > Center ∩ Backward** |  |  |  |  |  |  |
| 1. L Lingual gyrus | 61.5 (10.4) | 6.25 | **< .001** | 50.4 (6.5) | 0.32 | .374 |
| 2. R Occipital fusiform gyrus | 62.7 (9.9) | 7.26 | **< .001** | 50.7 (4.7) | 0.80 | .239 |
| 3. L Occipitoparietal cortex* | 51.2 (8.9) | 0.75 | .312 | 52.6 (5.5) | 2.65 | **.012** |
| 4. R Occipitoparietal cortex* | 56.0 (7.3) | 4.66 | **< .001** | 53.6 (5.6) | 3.67 | **.001** |
| 5. R SPL/IPS | 54.9 (6.7) | 4.09 | **< .001** | 56.1 (7.5) | 4.57 | **< .001** |
| 6. L Precentral gyrus | 50.7 (5.6) | 0.68 | .317 | 51.4 (4.8) | 1.59 | .089 |
| 7. R Precentral gyrus | 52.8 (6.7) | 2.39 | **.021** | 53.9 (5.9) | 3.77 | **.001** |
| **Right > Center ∩ Forward** |  |  |  |  |  |  |
| 1. L Occipital pole | 60.7 (9.8) | 6.19 | **< .001** | 50.6 (5.0) | 0.73 | .249 |
| 2. R Occipital fusiform gyrus | 60.3 (10.8) | 5.40 | **< .001** | 51.2 (5.7) | 1.15 | .175 |
| 3. L Occipitoparietal cortex* | 56.1 (7.9) | 4.37 | **< .001** | 54.3 (5.3) | 4.57 | **< .001** |
| 4. R Occipitoparietal cortex* | 53.0 (6.8) | 2.48 | **.020** | 52.2 (5.4) | 2.27 | **.024** |
| 5. L SPL/IPS | 53.3 (6.9) | 2.74 | **.012** | 54.1 (4.8) | 4.85 | **< .001** |
| 6. R SPL | 52.3 (5.6) | 2.36 | **.021** | 55.8 (5.9) | 5.53 | **< .001** |
| 7. L Precentral gyrus | 51.0 (5.3) | 1.05 | .222 | 56.3 (5.3) | 6.72 | **< .001** |
| 8. R Precentral gyrus | 50.1 (5.0) | 0.15 | .495 | 53.3 (5.3) | 3.54 | **.002** |
| 9. R Cerebellum VI (lateral) | 48.5 (6.3) | -1.31 | .901 | 52.0 (4.4) | 2.53 | **.014** |
| 10. R Cerebellum VI (medial) | 50.2 (6.1) | 0.17 | .495 | 51.0 (5.7) | 1.01 | .201 |
| 11. R Cerebellum Crus II | 49.9 (4.4) | -0.19 | .606 | 50.9 (5.1) | 0.97 | .201 |
| 12. L Middle temporal gyrus | 51.4 (6.3) | 1.24 | .177 | 52.6 (5.5) | 2.63 | **.012** |

*Note.* Mean (*SD*) balanced decoding accuracy across participants (*N* = 32), compared against chance (50%) with one-sided one-sample *t*-tests; *p*-values are FDR-corrected across the 19 ROIs, separately for each task. Bold *p*-values: *p*<sub>FDR</sub> < .05. SPL = superior parietal lobe; IPS = intraparietal sulcus; L = left; R = right. Numbers correspond to the ROI numbering in Figure 4. \*Part of a cluster spanning both hemispheres that was split along the midsagittal plane into a left and a right ROI.

Interestingly, despite their common recruitment during external and internal attentional shifts, several ROIs exhibited significant within-task decoding in only one of the two tasks. This distinction followed a partly systematic anatomical pattern. Occipital regions, including the lingual gyrus, occipital pole, and occipital fusiform gyrus, supported decoding of external but not internal attentional direction. Conversely, several precentral regions supported decoding of internal but not external attentional direction. Superior parietal and occipitoparietal regions generally supported decoding in both tasks. These findings may reflect distinct functional contributions to external and internal attentional orienting, although differences in decoding sensitivity across tasks cannot be ruled out. Cross-decoding analyses can provide further insight into whether directional information is represented similarly across the two tasks.

#### Cross-task decoding

We next tested whether classifiers trained to discriminate leftward and rightward attention shifts in the localizer task could also distinguish backward from forward transitions in serial order WM. Based on the hypothesized spatial organization of serial order information in WM, forward transitions were mapped onto rightward and backward transitions onto leftward attention shifts. This cross-task decoding was tested in the 11 ROIs that showed significant decoding in the localizer task. Mean transfer accuracy was above chance in the L occipital pole (Right > Center ∩ Forward; *M* = 51.4%, *SD* = 3.7%, *t*_(31)_ = 2.13, *p* = .021, uncorrected; Fig. 6A), but this effect did not survive FDR correction (*p*_FDR_ = .23). Because the decision boundary learned in the localizer task need not be optimal for the WM task, we additionally assessed transfer with the AUC, which is independent of the position of the decision boundary. In the L occipital pole, the AUC was significantly above .5 after FDR correction (*M* = 0.521, *SD* = 0.042, *t*_(31)_ = 2.85, *p*_FDR_ = .042), indicating that the localizer classifier separated forward from backward transitions in this ROI (Fig. 6B). In the remaining ROIs, neither transfer accuracy (all *p*_FDR_ ≥ .33) nor AUC (all *p*_FDR_ ≥ .21) differed from chance.

**Figure 6.**
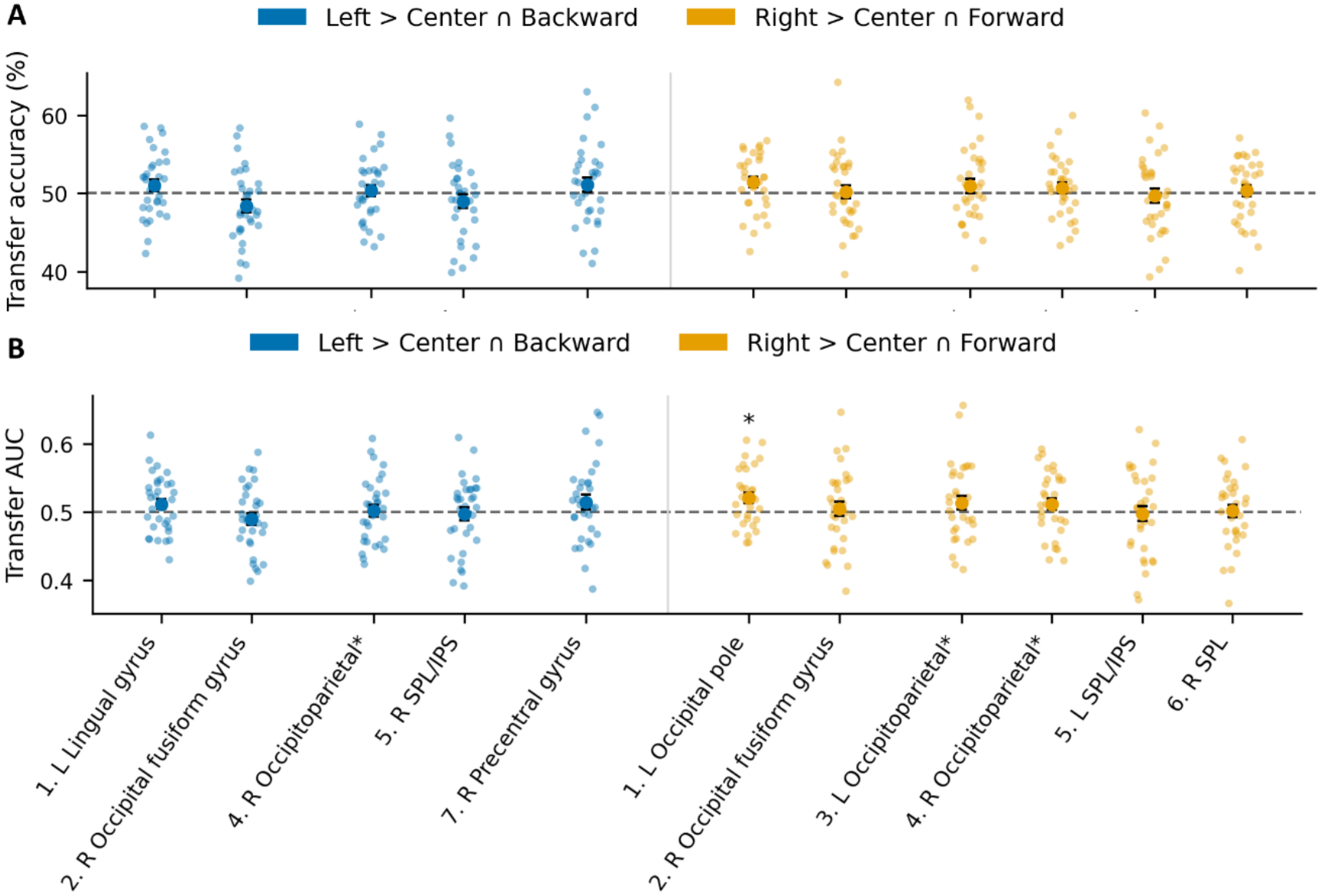
Cross-task (transfer) decoding from the attentional localizer task to the serial order WM task in the 11 ROIs with significant decoding in the localizer task. Classifiers trained to discriminate leftward vs. rightward attention shifts in the localizer task were tested on WM trials, with backward transitions mapped onto leftward and forward transitions onto rightward shifts. **(A)** Transfer accuracy. **(B)** Area under the receiver operating characteristic curve (AUC). Blue and orange indicate ROIs defined by the Left > Center ∩ Backward and Right > Center ∩ Forward conjunctions, respectively. Individual dots represent participant-level values. Group means are shown with error bars representing ±1 SEM. The dashed horizontal line indicates chance level (50% accuracy; AUC = .5). Asterisks indicate values significantly above chance (one-sided one-sample *t*-tests, FDR-corrected across the 11 ROIs; *p < .05). Numbers correspond to the ROI numbering in Figure 4; ROI names marked with an asterisk were part of a cluster spanning both hemispheres that was split along the midsagittal plane into a left and a right ROI.

To further characterize the transfer effect in the L occipital pole, we examined classification accuracy separately for forward and backward transitions. Descriptively, the above-chance transfer accuracy was driven by backward transitions, which were classified as leftward attention shifts on 54.0% of trials (*SD* = 11.0%, *t*_(31)_ = 2.05, *p*_FDR_ = .13), whereas forward transitions were classified as rightward attention shifts at chance level (*M* = 48.8%, *SD* = 10.1%, *t*_(31)_ = −0.67, *p*_FDR_ = .86). However, neither effect survived FDR correction, and accuracy did not differ significantly between forward and backward transitions (*t*_(31)_ = −1.48, *p*_FDR_ = .43). This asymmetry was not inherited from the classifier training: in the localizer task, leftward and rightward shifts were decoded equally well in this ROI (*t*_(31)_ = 0.27, *p*_FDR_ = .94).

#### Control analyses

A similar pattern of results was obtained in ROIs defined by the (Left + Right) > Center contrast of the localizer task (Supplementary Tables 3 and 4), which does not distinguish between leftward and rightward shifts, so that ROI selection was independent of the direction of attention (Supplementary Fig. S2). Of these 10 ROIs, 3 discriminated leftward from rightward attention shifts (L and R occipital cortex, R SPL) and 9 discriminated forward from backward transitions after FDR correction. Cross-task decoding was again observed only in the L occipital ROI, where both transfer accuracy (*M* = 52.8%, *p*_FDR_ = .001) and AUC (*M* = 0.536, *p*_FDR_ < .001) exceeded chance. As in the conjunction-defined ROIs, this effect was driven by backward transitions (57.8% vs. 47.9% for forward transitions).

## Discussion

In the present study, we combined univariate and multivariate analyses of fMRI data acquired during two separate tasks to investigate whether attentional shifts in external visual space and transitions between serial positions in verbal WM rely on shared neural mechanisms. In particular, we examined whether neural activity patterns in task-relevant regions carry information about shift direction within each domain and whether this directional information generalizes across domains. Firstly, the results of our univariate conjunction analyses revealed overlapping recruitment of a network of occipital and dorsal frontoparietal regions, including the intraparietal sulcus (IPS), superior parietal lobule (SPL), dorsal premotor cortex (PMd) and frontal eye fields (FEF). Importantly, the hemispheric distribution of the overlapping parietal activations was consistent with the known functional organization of the spatial attention network (Mesulam, 1981), with right-lateralized recruitment for leftward shifts and backward transitions and bilateral, but predominantly left-hemispheric, recruitment for rightward shifts and forward transitions. Secondly, despite this anatomical overlap and reliable within-task decoding, multivariate classification analyses provided no evidence for shared direction-specific frontoparietal representations across the two tasks. Together, these findings suggest that attentional shifts in external visual space and transitions between serial positions in verbal WM recruit overlapping brain regions but provide limited evidence for shared direction-specific neural activity patterns.

In contrast to previous neuroimaging studies that primarily examined the representation of individual serial positions (e.g., Attout et al., 2026; Maucci et al., 2026), the present study focused on the attentional operations involved in transitioning between these positions. Our results highlight the shared neural correlates of serial order retrieval in verbal WM and attentional orienting in visual space. In doing so, they provide direct empirical evidence for a role for the dorsal attention network in serial order WM. Dorsal frontoparietal regions, particularly the IPS and adjacent superior parietal regions, have been consistently implicated in the maintenance and retrieval of serial order information in WM (Attout et al., 2022, 2014; Cristoforetti et al., 2022; Majerus et al., 2010, 2006; Marshuetz et al., 2000; Maucci et al., 2026). These parietal regions, together with the FEF, constitute core components of the dorsal attention network and are critically involved in the allocation and shifting of visuospatial attention (Corbetta et al., 2000; Corbetta and Shulman, 2002; Gillebert et al., 2011). Given their established role in spatial attention, the recruitment of dorsal frontoparietal regions during serial order processing has therefore been proposed to reflect attentional mechanisms supporting the selection and prioritization of information in WM (Majerus et al., 2018, 2012). The present study brings these two lines of research together by directly demonstrating overlapping recruitment of these regions during attentional shifts in external visual space and transitions between serial positions in verbal WM.

Interestingly, the anatomical overlap observed in the present study was also consistent with the general functional organization of the neural network supporting visuospatial attention. Specifically, overlapping parietal activation during leftward attentional shifts and backward transitions was observed in the right SPL and IPS, whereas overlapping activation during rightward attentional shifts and forward transitions was observed predominantly in the left SPL and IPS, with additional recruitment of the right SPL. This asymmetric pattern of parietal recruitment is consistent with classical accounts of hemispheric specialization for spatial attention (Heilman and Van Den Abell, 1980; Mesulam, 1981), according to which the left hemisphere primarily contributes to attentional orienting toward contralateral space, whereas the right hemisphere contributes to attentional orienting toward both hemifields. Although the present conjunction analyses do not establish hemispheric differences in the neural mechanisms underlying serial order retrieval, the observed pattern of overlap is compatible with the recruitment of spatially organized attentional mechanisms during serial order WM processing. Together, the anatomical distribution and hemispheric organization of the overlapping activity observed in the present study are consistent with the proposal that the retrieval of serially ordered information in verbal WM recruits neural circuitry typically associated with the control of visuospatial attention.

Our within-task decoding results in the WM task further showed that neural activity patterns in several of these regions carry information about the direction of transitions between serial positions in verbal WM. These findings add to previous neuroimaging evidence showing that neural activity in the IPS is sensitive to the ordinal distance between memorized items (Attout et al., 2022, 2014) and that neural activity patterns in the IPS and FEF carry information about the serial position of individual WM items (Cristoforetti et al., 2022; Maucci et al., 2026). Moreover, successful decoding of transition direction was also observed in ROIs defined exclusively on the basis of the attentional localizer task, independently of the WM data (see Supplementary Fig. S2). Whereas previous multivariate studies demonstrated that neural activity patterns carry information about individual positions, the present study provides evidence for the decodability of transition direction. Interestingly, despite their common recruitment during external and internal attention shifts, several of these ROIs exhibited significant within-task decoding in only one of the two tasks. Occipital regions predominantly supported decoding of external attentional direction whereas several precentral regions supported decoding of internal transition direction. SPL and occipitoparietal regions generally supported decoding in both tasks. These differences may reflect distinct functional contributions to external and internal attentional orienting. For instance, spatially selective modulation of sensory processing in occipital regions may be more pronounced during external attentional orienting. Decoding in SPL and occipitoparietal regions may reflect their involvement in attentional control across both domains. However, differences in decoding sensitivity across tasks cannot be ruled out.

The presence of directional information within the same regions does not necessarily imply that this information is represented similarly across tasks. Indeed, despite the overlapping recruitment of dorsal frontoparietal regions during both tasks, and despite successful within-task decoding of attentional shift direction and serial order transition direction in these regions, no significant cross-task decoding was observed. Apart from the left occipital cortex, neural activity patterns distinguishing leftward from rightward attentional shifts in external space did not reliably discriminate backward from forward transitions through the WM sequence. Thus, although the univariate findings point toward shared neural substrates for spatial attentional orienting and serial order retrieval, the multivariate findings provide limited evidence that these processes are implemented through a common direction-sensitive neural code.

These findings contrast with those of Zhou et al. (2022), who demonstrated successful cross-decoding of selected spatial locations between perceptual attention and visual WM. However, their pre-cue and retro-cue tasks were closely matched in terms of stimuli, spatial locations, and selection demands. In both tasks, attention was directed toward corresponding spatial locations. In contrast, the present study examined serial order retrieval in verbal WM, where words were presented sequentially at the center of the screen and no external spatial reference frame was provided. Any spatial effects associated with serial order transitions would therefore have to arise internally. The present findings are more consistent with those of Tamber-Rosenau et al. (2011), who observed distinguishable activity patterns during external and internal attentional shifts despite overlapping frontoparietal recruitment. In their paradigm, participants shifted attention between two spatial locations in the external domain and between two mental counters in WM. Thus, similar to the present study, external and internal attention operated on different types of representations. These differences raise the possibility that cross-task generalization depends on both the similarity of the attentional demands and the nature of the attended representations.

In the specific context of serial order WM, Attout et al. (2026) recently demonstrated that neural activity patterns in the IPS generalized between spatial and serial positions during WM encoding (Attout et al., 2026). However, they found no evidence for such generalization during retrieval, consistent with the limited cross-task generalization observed in the present study. Another important distinction concerns the attentional operations under investigation. Whereas Attout et al. (2026) examined the neural representation of individual positions, the present study focused on the direction of transitions between positions during retrieval. Taken together, these findings raise the possibility that cross-task generalization depends not only on the attentional operations involved but also on the stage of WM processing. From this perspective, anatomical overlap may reflect either common representational mechanisms or common cognitive operations performed on distinct representations. The limited cross-task generalization illustrates the importance of distinguishing between these possibilities when interpreting the overlapping recruitment of frontoparietal regions across cognitive domains.

At the theoretical level, most computational models of serial order WM assume that memory items are associated with positional or contextual markers that specify their position within a sequence. However, the nature of these positional markers differs substantially between theoretical accounts (Majerus and Attout, 2018). A central question in this context is whether serial order information is represented in spatial or temporal terms. According to the mental whiteboard account (Abrahamse et al., 2017, 2014), serial order information is represented by mapping successive items onto an internal spatial reference frame, preferentially organized from left to right in individuals accustomed to left-to-right reading. Attentional mechanisms operating on this internal spatial layout allow for the selection and retrieval of individual items from WM. On the one hand, the overlapping recruitment of the dorsal attention network observed in the present study is consistent with this account and with the proposal that attentional mechanisms typically involved in visuospatial processing contribute to the retrieval of serially ordered information in verbal WM. Moreover, together with previous behavioral evidence (Rasoulzadeh et al., 2021; Sahan et al., 2022; Schroth et al., 2025; van Dijck et al., 2013), the present findings strengthen the case for a spatial representation of serial order information in verbal WM, without excluding a contribution of temporal representations (Attout et al., 2026). On the other hand, the absence of widespread cross-task generalization raises questions regarding the extent to which attentional orienting within such internal representations resembles attentional orienting in external space at the level of neural representations. One possibility is that the spatial reference frame onto which serial order information is mapped is not isomorphic with that underlying attentional orienting in external space. Whereas external attentional shifts may rely on an egocentric reference frame, attentional shifts in verbal WM may be defined relative to the internal structure of the memorized sequence, potentially reflecting an allocentric reference frame (Fragueiro et al., 2024). Such differences in spatial reference frames could limit cross-task generalization, even if serial order information is spatially organized. From this perspective, the present findings do not necessarily contradict the mental whiteboard account but suggest that the neural implementation of the proposed internal spatial layout may differ from that underlying attentional orienting in physical space.

An exception to the general absence of cross-task decoding was observed in the left occipital cortex. Importantly, cross-task generalization in the left occipital cortex was also observed when using ROIs defined independently of attentional shift direction, for which both classification accuracy and AUC were significantly above chance. Notably, this region supported significant within-task decoding in the localizer but not in the WM task, suggesting that a classifier trained on external attentional shifts may be more sensitive to weak directional information in verbal WM. The overlapping recruitment of frontoparietal regions is consistent with the broader proposal by van Dijck et al. (2013, 2014) that spatial attention contributes to serial order retrieval. Given the sensitivity of visual cortex to top-down attentional modulation, the occipital cross-task decoding effect may relate more specifically to the spatial biases in visual target detection observed in these studies. Furthermore, recent evidence shows that the direction and magnitude of horizontal gaze shifts reflect relative transitions between serial positions in verbal WM (Schroth et al., 2025). Occipital cross-task generalization may therefore reflect the spatial consequences of serial order retrieval rather than the spatial nature of the underlying representations themselves. Consistent with this interpretation, Rasoulzadeh et al. (2021) observed reduced posterior alpha power in the hemisphere contralateral to the presumed spatial position of the retrieved item in verbal WM (Rasoulzadeh et al., 2021).

Finally, we want to note that while performing multivariate analyses on univariately defined ROIs could in some circumstances be referred to as undesirable double dipping (Kriegeskorte et al., 2009), here the aim was to determine whether ROIs showing shared activity across tasks also relied on shared neural representations. Although this approach introduced potential non-independence between ROI selection and subsequent direction-sensitive decoding, supplementary analyses using ROIs defined by the overall effect of spatial attentional orienting yielded a similar pattern of results. Importantly, the main pattern of cross-task decoding did not depend on direction-specific ROI selection.

In summary, the present study provides direct evidence for the overlapping recruitment of occipital and dorsal frontoparietal regions during attentional orienting in external space and transitions through serially ordered information in verbal WM. By focusing on the direction of transitions between serial positions rather than the representation of individual positions, the present study extends previous research on the spatial organization of serial order information in verbal WM. The anatomical and hemispheric distribution of this overlap supports the involvement of visuospatial attention mechanisms in serial order retrieval. However, evidence for shared direction-specific neural activity patterns across tasks was limited. These findings raise the possibility that common attentional operations are implemented differently depending on the nature of the representations upon which attention operates. More generally, the present findings highlight the importance of distinguishing between shared neural circuitry and shared representational coding when investigating the contribution of spatial attentional mechanisms to serial order processing in WM.

