## Supplementary Material for "Shared parieto-frontal neural circuitry but distinct neural representations for spatial attention and serial-order retrieval from verbal working memory"

### Supplementary Methods

#### *Coordinates of areas of interest used for small volume corrections*

**Serial order WM literature.** Frontal cortex: left superior frontal gyrus (-22 -4 52) (Maucci et al., 2026); right superior frontal gyrus (28 -2 56) (Maucci et al., 2026). Parietal cortex: left precuneus (-10 -68 54) (Maucci et al., 2026); right superior parietal lobule (12 -68 54) (Maucci et al., 2026). Temporal cortex: left superior temporal gyrus (-48 -46 12) (Majerus et al., 2018). Occipital cortex: left lingual gyrus (-14 -92 -10) (Attout et al., 2014); right calcarine sulcus (14 -88 2) (Attout et al., 2014); Cerebellum: right lobule VI (30 -60 -34) (Majerus et al., 2006); right lobule VIIB (12 -78 -38) (Majerus et al., 2010); vermis (10 -68 -24) (Fias et al., 2003).

**Spatial attention literature.** Parietal cortex: left ventral intraparietal sulcus (-27 -76 33) (Corbetta et al., 2000); right ventral intraparietal sulcus (33 -72 27) (Corbetta et al., 2000).

### Supplementary Results

#### *Attentional localizer: Analysis on hit rate*

A 3 (cued location: left, center, right) × 2 (cue validity: valid vs. invalid) RM ANOVA on hit rates revealed a significant main effect of cued location ($F_{(2, 62)} = 4.02$, $p = .023$, $\eta^2_p = .115$), but neither a main effect of cue validity ($F_{(1, 31)} = 1.50$, $p = .230$, $\eta^2_p = .046$) nor an interaction between cued location and validity ($F_{(2, 62)} = 0.24$, $p = .791$, $\eta^2_p = .008$). Follow-up planned pairwise comparisons revealed that hit rates were significantly higher for center cues ($M = 96.84\%$, $SD = 4.35\%$) than for left cues ($M = 95.03\%$, $SD = 4.75\%$; $t_{(31)} = 2.73$, $p_{Bonferroni} = .031$, 95% CI [0.46, 3.17]) and right cues ($M = 95.10\%$, $SD = 5.41\%$; $t_{(31)} = 2.99$, $p_{Bonferroni} = .016$, 95% CI [0.55, 2.92]). Hit rates did not differ significantly between left and right cues ($t_{(31)} = -0.09$, $p_{Bonferroni} = 1.000$, 95% CI [−1.90, 1.74]). As for RT, similar results were observed when including trials with both short and long cue-to-target intervals (see below).

#### *Attentional localizer: Analysis including all cue-to-target intervals*

To assess the robustness of the behavioral findings, the analyses were repeated including trials with both short and long cue-to-target intervals. Consistent with the primary analysis, the RM ANOVA on RTs revealed a significant main effect of cue validity ($F(1, 31) = 48.80$, $p < .001$, $\eta^2_p = .612$) and a significant interaction between cued location and cue validity ($F(2, 62) = 79.13$, $p < .001$, $\eta^2_p = .719$), but no significant main effect of cued location ($F(2, 62) = 1.84$, $p = .168$, $\eta^2_p = .056$). Follow-up one-sample *t*-tests confirmed significant positive cue-validity effects for left ($M = 45.84$ ms, $SD = 30.03$ ms; $t(31) = 8.64$, $p < .001$, 95% CI [35.02, 56.67] ms) and right cues ($M = 53.50$ ms, $SD = 32.05$ ms; $t(31) = 9.44$, $p < .001$, 95% CI [41.95,

65.05]). Unlike in the primary analysis, a small but significant negative cue-validity effect was observed for center cues ($M = -12.76$ ms, $SD = 27.80$ ms; $t(31) = -2.60$, $p = .043$, 95% CI $[-22.78, -2.74]$). Cue-validity effects were significantly larger for left ($t(31) = 10.10$, $p < .001$, 95% CI $[46.77, 70.44]$) and right cues ($t(31) = 10.02$, $p < .001$, 95% CI $[52.77, 79.75]$) than for center cues, with no significant difference between left and right cues ($t(31) = -1.63$, $p = .342$, 95% CI $[-17.26, 1.95]$ ms).

The RM ANOVA on hit rates similarly revealed a significant main effect of cued location ($F(2, 62) = 3.47$, $p = .037$, $\eta^2_p = .101$), but neither a main effect of cue validity ($F(1, 31) = 0.02$, $p = .902$, $\eta^2_p < .001$) nor an interaction between cued location and cue validity ($F(2, 62) = 0.80$, $p = .455$, $\eta^2_p = .025$). Hit rates were significantly higher for center than for left cues ($t(31) = 2.73$, $p = .031$, 95% CI $[0.38, 2.62]$ percentage points), whereas the remaining comparisons were nonsignificant (both $p$s $\geq .086$). Overall, these findings corroborate the RT cue-validity effects observed in the primary analysis, without evidence of corresponding cue-validity effects on hit rates.

#### *Multivariate analyses in ROIs defined by the (Left + Right) > Center contrast*

To assess whether the multivariate results depended on the choice of conjunction-defined ROIs, we repeated the within-task and cross-task decoding analyses in ROIs defined by the (Left + Right) > Center contrast of the attentional localizer task ($p < .001$ uncorrected; **Supplementary Table 3**), resulting in 10 ROIs (**Supplementary Table 4**). Because this contrast does not distinguish between leftward and rightward shifts, ROI selection was independent of the classification of attention direction. The bilateral occipital cluster was split along the midsagittal plane into a left and a right ROI. All analyses were identical to those reported in the main text. *p*-values were FDR-corrected across the 10 ROIs for within-task decoding, and across the ROIs showing significant decoding in the localizer task for cross-task decoding.

In the attentional localizer task, leftward and rightward attention shifts could be decoded above chance in 3 of the 10 ROIs after FDR correction: the L occipital cortex (M = 68.9%, t(31) = 8.93), the R occipital cortex (M = 69.8%, t(31) = 9.27; both p_FDR < .001), and the R SPL (M = 53.5%, t(31) = 3.77, p_FDR = .001; Supplementary Fig. S2A). Decoding did not reach significance in the remaining ROIs (all p_FDR ≥ .060). In the WM task, forward and backward transitions could be decoded above chance in 9 of the 10 ROIs after FDR correction (M = 51.6–56.6%, all p_FDR ≤ .039; Supplementary Fig. S2B); only the R cerebellum Crus I did not reach significance (p_FDR = .077). Cross-task decoding was assessed in the 3 ROIs with significant decoding in the localizer task. As in the conjunction-defined ROIs, transfer was observed only in the L occipital cortex, where both transfer accuracy (M = 52.8%, SD = 4.4%, t(31) = 3.70, p_FDR = .001; Supplementary Fig. S2C) and AUC (M = 0.536, SD = 0.053, t(31) = 3.81, p_FDR < .001) were significantly above chance. In this ROI, backward transitions were classified as leftward attention shifts on

57.8% of trials (SD = 10.4%, $t(31) = 4.21$, $p\_FDR < .001$), whereas forward transitions were classified as rightward attention shifts at chance level (M = 47.9%, SD = 8.9%, $t(31) = −1.31$, $p\_FDR = .90$), and accuracy differed significantly between forward and backward transitions ($t(31) = −3.22$, $p\_FDR = .009$). Neither transfer accuracy nor AUC exceeded chance in the R occipital cortex and R SPL (all $p\_FDR ≥ .49$).

### Supplementary Figures

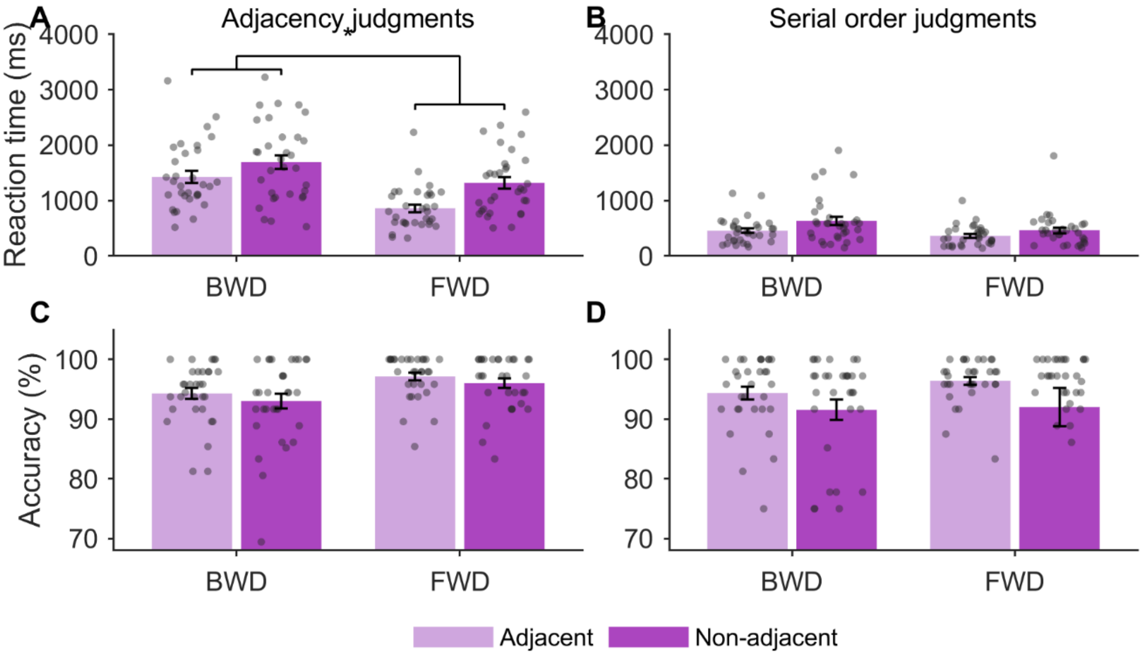


**Fig. S1.** Behavioral performance during the serial order WM task for all combinations of transition direction and item-pair distance. Mean reaction time (A, B) and accuracy (C, D) for adjacency (A, C) and serial order (B, D) judgments as a function of transition direction (BWD, backward; FWD, forward) and item-pair distance (adjacent, non-adjacent). The nested bracket in panel A indicates a significant interaction between transition direction and item-pair distance on reaction time for adjacency judgments ($F_{(1, 31)} = 5.55$, $p = .025$, $\eta^2_p = .152$), reflecting a larger increase in reaction time for non-adjacent relative to adjacent pairs during forward than during backward transitions. Follow-up pairwise comparisons showed that responses were slower for backward than forward transitions for both adjacent ($t_{(31)} = 8.19$, $p_{Bonferroni} < .001$, 95% CI [424.58, 706.12] ms) and non-adjacent item pairs ($t_{(31)} = 6.48$, $p_{Bonferroni} < .001$, 95% CI [257.18, 493.58] ms). Responses were also slower for non-adjacent than adjacent pairs during both forward ($t_{(31)} = 7.52$, $p_{Bonferroni} < .001$, 95% CI [332.51, 580.05] ms) and backward transitions ($t_{(31)} = 3.53$, $p_{Bonferroni} = .005$, 95% CI [112.64, 419.97] ms). No other interactions were significant. Bars represent group means with individual data overlaid (N = 32), error bars indicate ±1 standard error of the mean (SEM).

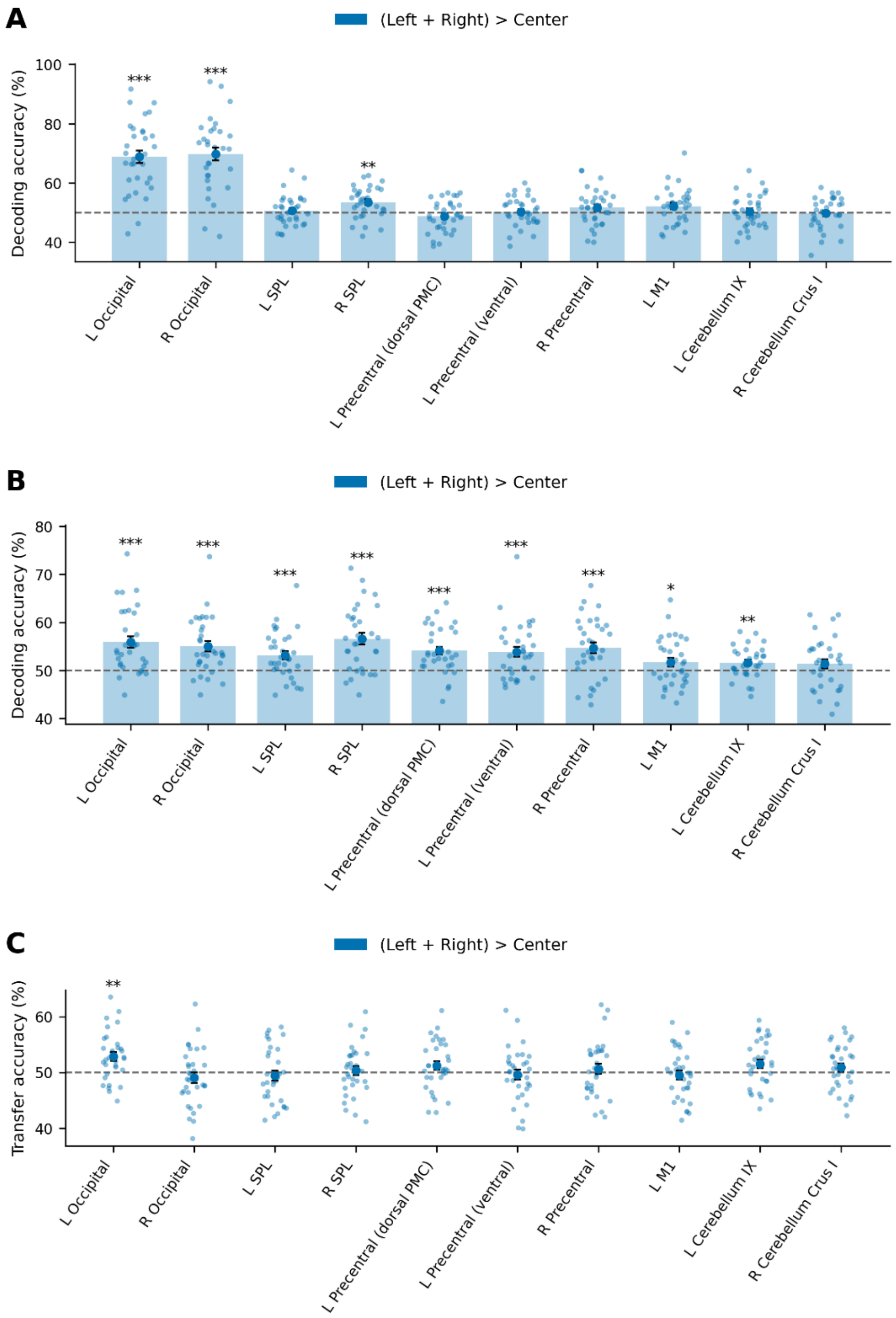


**Fig. S2.** Decoding accuracy in the 10 ROIs defined by the (Left + Right) > Center contrast of the attentional localizer task. (A) Cross-validated decoding of leftward vs. rightward attention shifts within the attentional localizer task. (B) Cross-validated decoding of forward vs. backward transitions within the serial order WM task. (C) Cross-task (transfer) decoding of forward vs. backward transitions with classifiers trained on the localizer task; statistics are FDR-corrected across the 3 ROIs with significant decoding in the localizer task (L occipital, R occipital, R SPL). Individual dots represent participant-level decoding accuracies. Group means are shown with error bars representing ±1 SEM. The dashed horizontal line indicates chance-level performance (50%). Asterisks indicate significant above-chance decoding (one-sided one-sample *t*-tests, FDR-corrected across ROIs; *$p < .05$, **$p < .01$, ***$p < .001$).

### Supplementary Tables

**Supplementary Table 1.** Univariate conjunction analysis of spatial attention shifts and WM probing: clusters at $p < .001$, uncorrected, used to define the ROIs

| **Contrast** | **Peak** | **X mm** | **Y mm** | **Z mm** | **T** | ***k voxels*** |
| --- | --- | --- | --- | --- | --- | --- |
| Left>Center ∩ Backward | | | | | | |
| | R Occipital fusiform gyrus | 24 | -88 | -6 | 7.19 | 249 |
| | R SPL/IPS | 18 | -66 | 60 | 5.50 | 1018 |
|  | R IPS | 28 | -50 | 52 | 4.65 |  |
| | R Precentral gyrus (PMd/FEF) | 40 | -4 | 56 | 5.39 | 722 |
| | R IPS *(bilateral cluster)* | 32 | -76 | 28 | 4.81 | 1022 |
|  | R Intracalcarine cortex | 16 | -78 | 16 | 4.73 |  |
|  | L Cuneus | -4 | -74 | 20 | 4.50 |  |
|  | L Intracalcarine cortex | -22 | -74 | 4 | 4.36 |  |
|  | R Cuneus | 4 | -72 | 22 | 4.34 |  |
|  | L Lingual gyrus | -12 | -70 | 0 | 4.26 |  |
| | L Lingual gyrus | -14 | -88 | -8 | 4.35 | 126 |
| | L Precentral gyrus (PMd) | -18 | -18 | 70 | 4.30 | 92 |
| Right > Center ∩ Forward | | | | | | |
| | L Occipital pole | -16 | -90 | -6 | 6.64 | 287 |
| | | -28 | -82 | -10 | 5.11 | |
| | L IPS *(bilateral cluster)* | -24 | -80 | 24 | 5.61 | 1773 |
|  | R Intracalcarine cortex | 14 | -76 | 16 | 5.43 |  |
|  | R Lingual gyrus | 14 | -66 | 2 | 4.86 |  |
|  | L Intracalcarine cortex | -2 | -74 | 12 | 4.65 |  |
|  | L Intracalcarine cortex | -20 | -68 | 8 | 4.18 |  |
| | L Precentral gyrus (PMd/FEF) | -30 | -8 | 50 | 4.94 | 633 |
| | | -48 | -4 | 40 | 4.52 | |
| | L SPL/IPS | -18 | -58 | 50 | 4.86 | 609 |
| | R Cerebellum VI (lateral) | 32 | -56 | -32 | 4.62 | 199 |
| | R Cerebellum VI (medial) | 14 | -72 | -20 | 4.41 | 95 |
| | R Occipital fusiform gyrus | 20 | -84 | -4 | 4.38 | 115 |
| | R Precentral gyrus (PMd/FEF) | 32 | -10 | 50 | 4.20 | 166 |
| | R SPL | 14 | -64 | 58 | 3.98 | 81 |
| | R Cerebellum Crus II | 8 | -76 | -38 | 3.72 | 25 |
| | L Middle temporal gyrus | -52 | -56 | 8 | 3.72 | 44 |

Notes: Results of the second-level conjunction analyses, thresholded at $p < .001$ (uncorrected) with a minimum cluster size of 20 voxels. Coordinates are in MNI space. Indented rows are local maxima within the cluster. Anatomical labels were obtained from the SPM Anatomy Toolbox (Eickhoff et al., 2005). All reported clusters were used as ROIs in the multivariate pattern analyses (Figure 4); the two clusters spanning both hemispheres were split along the midsagittal plane into a left and a right ROI. The number of voxels per ROI across participants (median and range, $N = 32$) is reported in Supplementary Table 2. SPL = superior parietal lobe; IPS = intraparietal sulcus; PMd = dorsal premotor cortex; FEF = Frontal eye fields; L = left; R = right.

**Supplementary Table 2. Regions of interest (ROIs) used for multivoxel pattern classification.**

| Contrast | Region | Median | Range |
|---|---|---|---|
| Left>Center ∩ Backward | 1. L Lingual gyrus | 77.5 | 34–109 |
| | 2. R Occipital fusiform gyrus | 118 | 81–173 |
| | 3. L Occipitoparietal cortex* | 246 | 167–378 |
| | 4. R Occipitoparietal cortex* | 328.5 | 211–514 |
| | 5. R SPL/IPS | 539 | 441–757 |
| | 6. L Precentral gyrus | 62.5 | 34–106 |
| | 7. R Precentral gyrus | 381.5 | 266–570 |
| **Originally part of one bilateral cluster* | | | |
| Right>Center ∩ Forward | 1. L Occipital pole | 169.5 | 98–226 |
| | 2. R Occipital fusiform gyrus | 64.5 | 39–85 |
| | 3. L Occipitoparietal cortex* | 603.5 | 417–805 |
| | 4. R Occipitoparietal cortex* | 310 | 196–515 |
| | 5. L SPL/IPS | 322 | 213–407 |
| | 6. R SPL | 52.5 | 26–77 |
| | 7. L Precentral gyrus | 355.5 | 242–479 |
| | 8. R Precentral gyrus | 112.5 | 74–180 |
| | 9. R Cerebellum VI (lateral) | 198.5 | 124–274 |
| | 10. R Cerebellum VI (medial) | 104 | 45–143 |
| | 11. R Cerebellum Crus II | 28.5 | 10–42 |
| | 12. L Middle temporal gyrus | 34.5 | 19–73 |
| *Originally part of one bilateral cluster | | | |

*Note.* IPS = intraparietal sulcus. SPL = superior parietal lobe. L = Left. R = Right. ROIs were derived from group-level clusters of the conjunctions between the Left > Center contrast of the attentional localizer task and the Backward contrast of the WM task, and between the Right > Center contrast and the Forward contrast, thresholded at $p < .001$ (uncorrected). Median and range (minimum–maximum) of the number of voxels per ROI across participants ($N = 32$), in functional space (2 mm isotropic), after intersection with the participant-specific brain and gray matter masks. The occipitoparietal clusters in each conjunction spanned both hemispheres and were split along the midsagittal plane into a left and a right ROI. Full results of the group-level contrasts are reported in Supplementary Table 1. Numbers correspond to the ROI numbering in Figure 4.

**Supplementary Table 3. Regions activated during leftward and rightward attention shifts combined, (Left + Right) > Center, in the attentional localizer task (p < .001, uncorrected)**

| Contrast | Region | X mm | Y mm | Z mm | T | k voxels |
|---|---|---|---|---|---|---|
| (Left + Right) > Center | | | | | | |
| | R Occipital cortex (extending to L) | 20 | -84 | -4 | 8.17 | 9622 |
|  | R Intracalcarine cortex | 18 | -80 | 14 | 6.76 |  |
|  | L Lingual gyrus | -16 | -88 | -6 | 6.59 |  |
|  | R Occipital pole | 16 | -92 | 10 | 6.11 |  |
|  | L Lateral occipital cortex | -24 | -86 | 18 | 5.22 |  |
|  | R Angular gyrus | 42 | -58 | 18 | 5.13 |  |
|  | L Lingual gyrus | -2 | -74 | 18 | 4.95 |  |
|  | L Lateral occipital cortex | -48 | -80 | 8 | 4.75 |  |
|  | L Lingual gyrus | -14 | -62 | -6 | 4.13 |  |
| | R SPL | 14 | -64 | 60 | 5.70 | 989 |
|  | R IPS | 28 | -48 | 56 | 3.91 |  |
| | L Cerebellum IX | -14 | -54 | -50 | 5.48 | 105 |
| | R Precentral gyrus | 38 | -10 | 58 | 5.18 | 853 |
|  | R Middle frontal gyrus | 34 | 0 | 56 | 4.56 |  |
|  | R Precentral gyrus | 48 | 0 | 40 | 3.64 |  |
| | L Precentral gyrus (dorsal PMC) | -30 | -8 | 50 | 4.56 | 365 |
|  | L Superior frontal gyrus | -22 | -8 | 62 | 4.26 |  |
| | L Precentral gyrus (ventral) | -52 | -4 | 36 | 4.39 | 86 |
| | *R Cerebellum IX* | *12* | *-56* | *-50* | *4.30* | *32* |
| | L SPL | -8 | -48 | 52 | 4.16 | 387 |
|  | L SPL/IPS | -20 | -60 | 54 | 3.92 |  |
|  | L SPL/IPS | -14 | -68 | 54 | 3.87 |  |
| | L Primary motor cortex (M1) | -18 | -22 | 74 | 4.10 | 57 |
| | R Cerebellum Crus I | 40 | -54 | -32 | 3.88 | 54 |
| | *L Superior frontal gyrus* | *-14* | *6* | *58* | *3.88* | *52* |

Notes: IPS = intraparietal sulcus; SPL = superior parietal lobe; PMC = premotor cortex L = left hemisphere; R = right hemisphere. Results of second-level random-effects analysis (one sample t-test) of the (Left + Right) > Center contrast, uncorrected for multiple comparisons (thresholded at $p < .001$). Coordinates are in MNI space. Indented rows are local maxima within the cluster listed above them. The occipital cluster spanned both hemispheres. Regions in italics were not retained for the classification analyses because they contained too few voxels after preprocessing (see note Supplementary Table 4). The anatomical labels for the MNI coordinates were obtained from the SPM Anatomy Toolbox (Eickhoff et al., 2005).

**Supplementary Table 4. ROIs derived from the (Left + Right) > Center contrast, used for multivoxel pattern classification in the control analyses**

| Contrast | Region | Median | Range |
| --- | --- | --- | --- |
| (Left + Right) > Center | L Occipital cortex* | 2285 | 1882–2873 |
| | R Occipital cortex* | 2736.5 | 2267–3463 |
| | R SPL | 539.5 | 445–792 |
| | L Cerebellum IX | 91 | 31–124 |
| | R Precentral gyrus | 430.5 | 299–656 |
| | L Precentral gyrus (dorsal PMC) | 232.5 | 137–325 |
| | L Precentral gyrus (ventral) | 57 | 44–80 |
| | L SPL | 201.5 | 164–262 |
| | L Primary motor cortex (M1) | 46.5 | 32–66 |
| | R Cerebellum Crus I | 66.5 | 40–93 |

*Note.* IPS = intraparietal sulcus; PMC = premotor cortex; SPL = superior parietal lobe. ROIs were derived from group-level clusters of the (Left + Right) > Center contrast in the attentional localizer task, thresholded at $p < .001$ (uncorrected; minimum cluster size 20 voxels). Full results of the group-level contrast at this threshold are reported in Supplementary Table 3. Median and range (minimum–maximum) of the number of voxels per ROI across participants ($N = 32$), in functional space (2 mm isotropic), after intersection with the participant-specific brain and gray matter masks. Two further clusters (R cerebellum IX and L superior frontal gyrus) were excluded because they contained fewer than 10 voxels in 7 and 10 participants, respectively. *The occipital cluster spanned both hemispheres and was split along the midsagittal plane into a left and a right ROI.
